# Multiscale analysis of hyperbolic geometry across neuroscience and artificial intelligence

**DOI:** 10.64898/2026.11.26.769613

**Authors:** Ding Zhou

## Abstract

For decades, neuroscience and artificial intelligence have promoted each other’s development through a reciprocal exchange of ideas. However, whether biological and artificial neural networks may share common geometric principles remains unresolved. The growing evidence of hyperbolic geometry in biological neural systems, together with its increasing use in artificial intelligence, motivates this cross-scale investigation. Here, we synthesize existing research and present three complementary MRI-based analyses: we examined geometric constraints and uncertainty in brain microstructure, investigated hyperbolic interventions in the latent space of MRI generative models, and found that hyperbolic embeddings outperformed Euclidean embeddings in modeling connectome distances. Based on these findings and previous research, we propose the Multiscale Hyperbolic Brain Hypothesis and explore its implications toward Hyperbolic Neural-AI as a potential paradigm for artificial intelligence.

**Significance Statement:** Understanding whether brains and artificial neural networks share geometric organizational principles could deepen our understanding of biological intelligence and advance artificial intelligence. Using magnetic resonance imaging as a common framework, this work connects geometric constraints and uncertainty in brain microstructure, controlled hyperbolic interventions in MRI generative models, and comparisons of Euclidean and hyperbolic representations of structural brain connectivity. By integrating these complementary analyses with recent research, the study provides a foundation for investigating whether biological and artificial neural systems share geometric principles and how insights into brain organization might guide the development of artificial intelligence.

## Main

Neuroscience and artificial intelligence have evolved through a longstanding exchange of ideas (*1, 2*). From early mathematical descriptions of neurons and the perceptron to modern artificial neural networks (*3–5*), biological principles of information processing have repeatedly inspired computational models (*6–8*). Conversely, advances in machine learning have provided increasingly powerful tools for predicting neural activity, modeling biological mechanisms, and reconstructing neural circuits (*9–11*). This reciprocal relationship has shaped both fields, yet a fundamental question remains unresolved: what geometric principles, if any, are shared by biological and artificial neural networks (*12–15*)?

Recent studies have suggested that Euclidean geometry may not fully capture the organization of biological neural systems (*14–16*). Hyperbolic spaces, characterized by negative curvature and exponential volume growth, offer a natural mathematical framework for representing hierarchical relationships and complex networks (*17–19*). Evidence favoring hyperbolic descriptions has emerged in neural and perceptual representations (*20, 21*) and in structural and functional connectomes (*22, 23*). In parallel, machine learning researchers have developed hyperbolic learning methods to encode hierarchical information (*24–27*). Despite these advances, the relationship between non-Euclidean geometric descriptions of biological neural systems and artificial models remains incompletely understood (*28, 29*). In particular, it remains an open question whether geometric principles can provide a common framework for understanding brain microstructure, structural connectivity, and learned representations, and whether emerging insights into the geometric organization of biological neural systems can guide advances in artificial intelligence and reveal fundamental principles shared by biological and artificial neural networks.

Addressing this question requires examining how geometric descriptions relate to biological organization inferred from measurements and to representations learned by machine learning models. Because these descriptions arise at different scales and under different modeling assumptions, their interpretation requires complementary forms of evidence. Magnetic resonance imaging (MRI) provides a common empirical setting for investigating these relationships. Diffusion MRI enables characterization of tissue microstructure (*30, 31*) and reconstruction of white-matter pathways (*32, 33*), while multimodal MRI datasets have been widely used to train machine learning models (*34, 35*). Together, MRI measurements and computational models enable complementary analyses of geometric constraints and hyperbolic interventions across multiple scales in neuroscience and artificial intelligence.

Here, we investigate this question through three complementary MRI-based computational analyses. First, we characterize the spatial organization of brain tissue microstructure using simulation-based inference (*31, 36*), quantifying posterior uncertainty and dependencies among inferred biophysical parameters (*37,38*) (Fig. 1). Second, we develop curvature-controlled hyperbolic operations in the latent space of our pretrained MRI generative models (*39*) to investigate how geometric interventions influence learned representations (Fig. 2). Third, we reconstruct a diffusion MRI-derived structural connectome (*33, 40*) and compare the fidelity of Euclidean and hyperbolic embeddings at whole-brain and regional scales (Fig. 3). Together, these analyses provide complementary findings across brain microstructure, learned representations, and structural connectome geometry. They motivate the Multiscale Hyperbolic Brain Hypothesis as a testable framework for investigating the role of hyperbolic geometry in biological neural systems, while informing artificial intelligence architectures that integrate geometric principles with biological learning rules (Table 1).

**Table 1:** From the Multiscale Hyperbolic Brain Hypothesis to Hyperbolic Neural AI. (**A**) The proposed Multiscale Hyperbolic Brain Hypothesis for geometric organization across biological neural scales. (**B**) A conceptual comparison between conventional neural networks and the proposed extension toward Hyperbolic Neural AI.

| **A. Multiscale Hyperbolic Brain Hypothesis** |  |  |
|---|---|---|
| Core hypothesis | Hyperbolic geometric principles may organize neural systems across scales |  |
| Scales | Microstructure, connectomes, neural representations;<br>functional activity and metabolic dynamics, and beyond |  |
| Open question | Whether hyperbolic geometry reflects intrinsic neural organization |  |
| Proposed validation | Cross-subject, cross-species, and cross-circuit comparisons;<br>voxel-to-neuron structural, functional, and representational analyses |  |
| **B. From Conventional Neural Networks to Hyperbolic Neural AI** |  |  |
| **Feature** | **Conventional Neural Networks** | **Hyperbolic Neural AI** |
| Spatial expansion | Polynomial (*V* ∝ *r*<sup>*D*</sup>) | Exponential (*V* ∝ *e*<sup>*r*</sup>) |
| Network structure | No prescribed hierarchy; potential crowding | Hierarchical, tree-like organization |
| Latent representation | Implicit geometric structure | Explicit hyperbolic geometry |
| Learning rules | Predominantly backpropagation | Geometry-aware learning;<br>Hebbian and other biological learning rules |
| Learning dynamics | Gradient-driven updates | Activity-dependent adaptation |
| Sparsity | Broad gradient updates | Sparse neural activation;<br>selective local plasticity |

**Figure 1:**
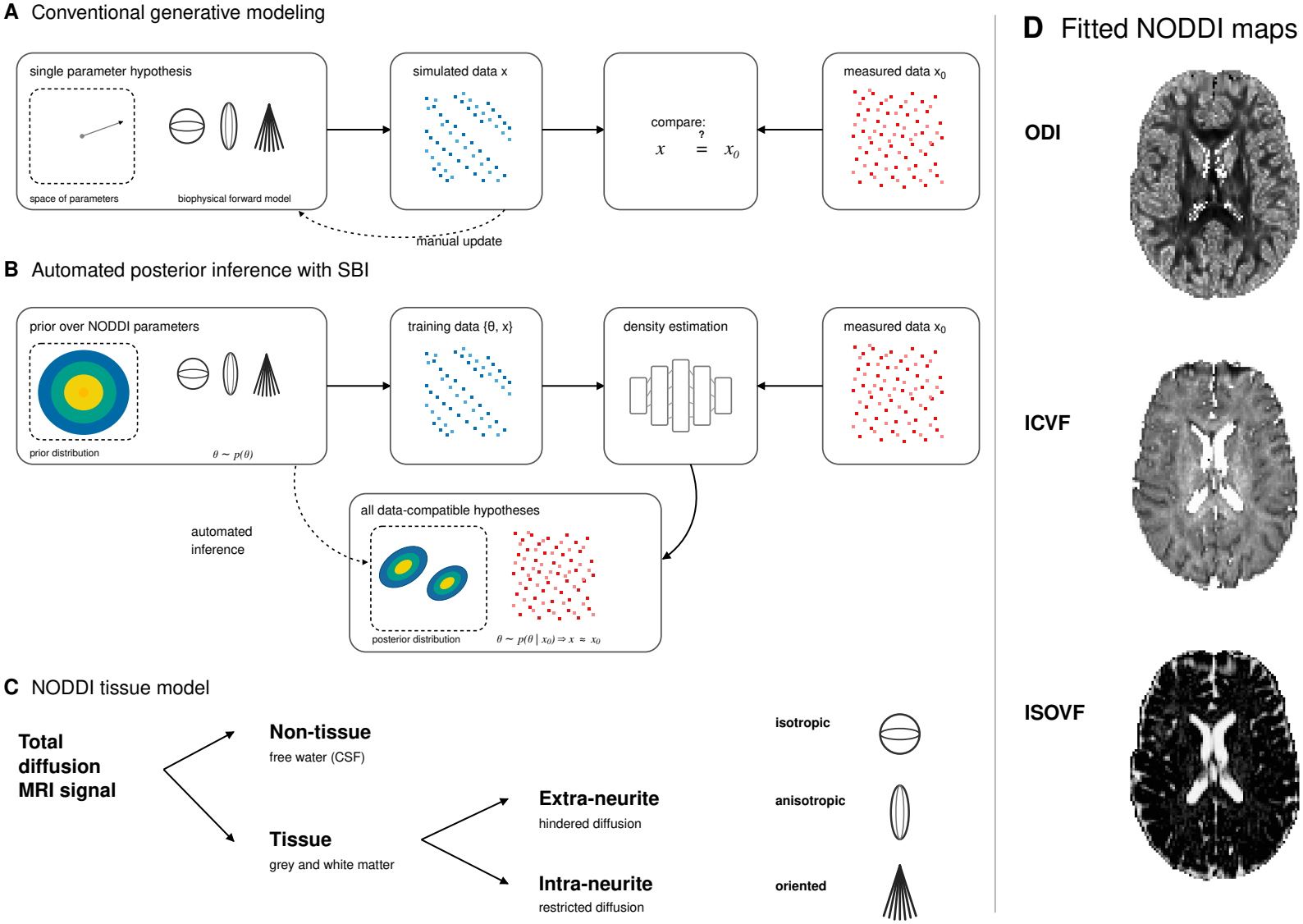
Geometric constraints and probabilistic inference of brain microstructure. (**A**) Conventional model fitting produces point estimates of microstructural parameters. (**B**) Simulation-based inference (SBI) combines parameter priors with simulations to estimate posterior distributions, capturing parameter uncertainty and dependencies. (**C**) NODDI tissue model comprising intra-neurite, extra-neurite, and isotropic compartments. (**D**) Whole-brain maps of orientation dispersion index (ODI), intracellular volume fraction (ICVF), and isotropic volume fraction (ISOVF) estimated using SNPE-C.

**Figure 2:**
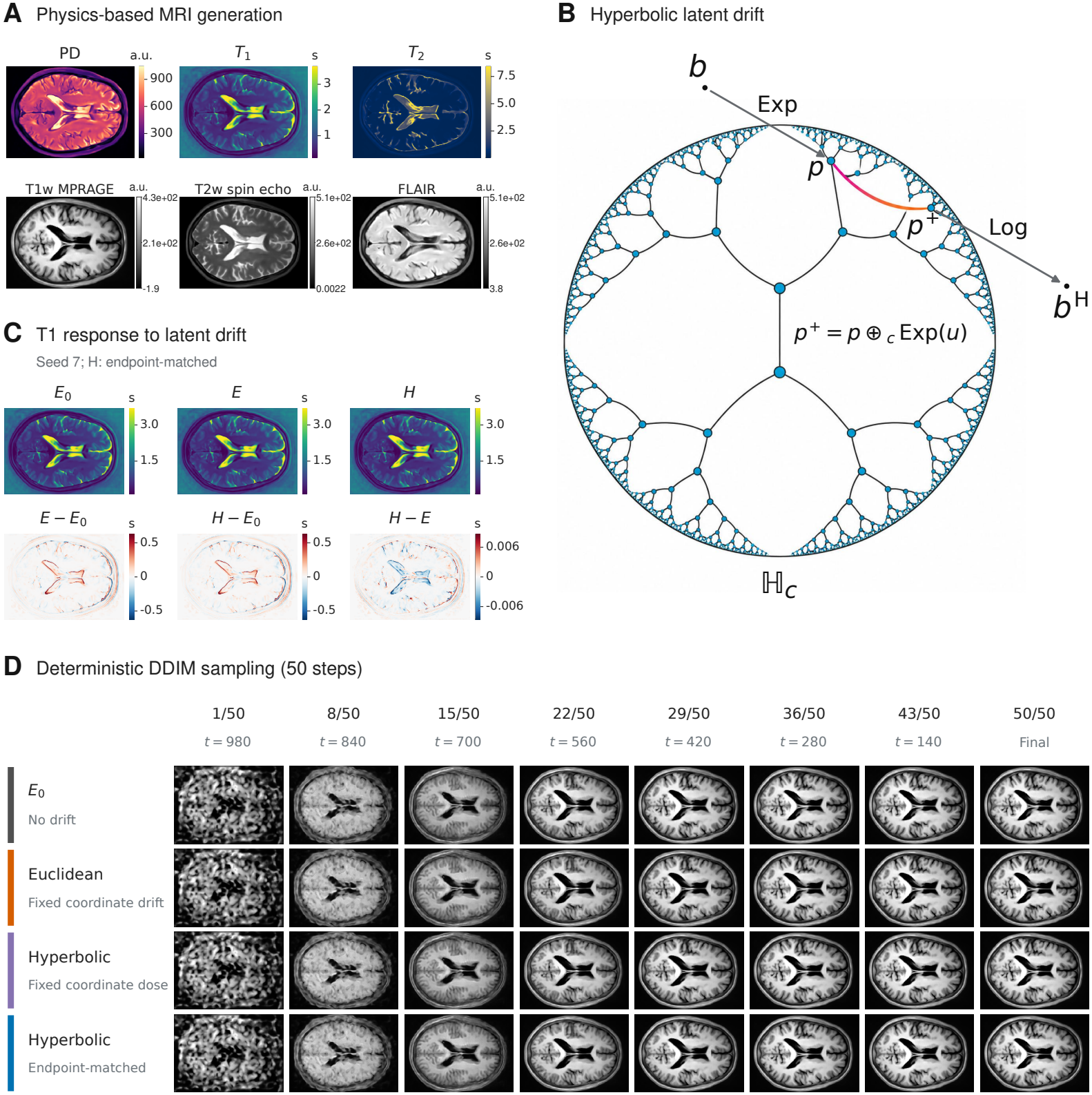
Curvature-controlled hyperbolic interventions in MRI generative models. (**A**) The pretrained physics-informed latent diffusion model generates proton density (PD), *T*_1_, and *T*_2_ maps, subsequently transformed into *T*_1_-weighted MPRAGE, *T*_2_-weighted spin-echo, and FLAIR images. (**B**) Hyperbolic latent intervention framework. Local latent vectors are mapped into Poincaré space of prescribed negative sectional curvature *K* = −*c*, updated through Riemannian operations, and mapped back to the model’s native latent coordinates. (**C**) Representative *T*_1_ maps (seed 7, *c* = 1) under baseline (*E*_0_), Euclidean (*E*), and endpoint-matched hyperbolic (*H*) interventions, with signed differences *E* − *E*_0_, *H* − *E*_0_, and *H* − *E* displayed using different color scales. (**D**) MRI synthesis at selected stages of 50-step DDIM sampling under baseline, Euclidean, fixed-dose hyperbolic, and endpoint-matched hyperbolic interventions.

**Figure 3:**
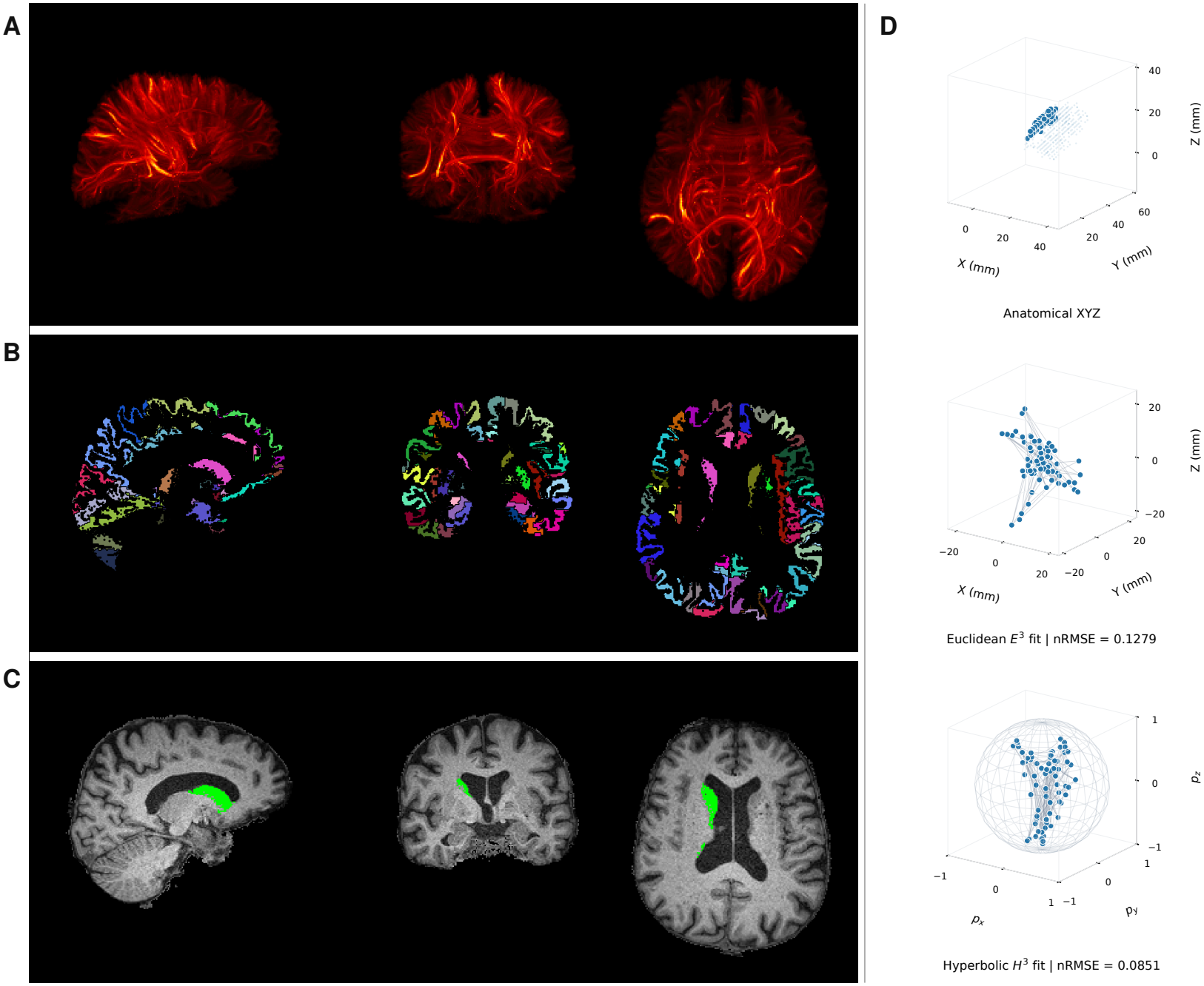
Hyperbolic embeddings of diffusion MRI-derived structural connectivity. (**A**) Whole-brain structural connectivity reconstructed using probabilistic diffusion tractography. (**B**) Anatomical parcellation into 120 regions using the AAL2 atlas. (**C**) Localization of AAL2 region 76 (green) on T1-weighted MRI. (**D**) Anatomical configuration, Euclidean (*E*^3^), and hyperbolic (*H*^3^) embeddings of ROI 76. Hyperbolic embedding achieved lower held-out nRMSE than Euclidean embedding for the regional connectome (0.0851 versus 0.1279; 33.4% reduction). Blue points denote landmarks, and connecting lines illustrate geometric connections.

## Results

### I: Geometric constraints and posterior uncertainty in brain microstructure

At the microstructural scale, brain tissue organization can be described through the orientation of neurites and the composition of distinct tissue compartments. We characterized these properties using the NODDI–Watson diffusion MRI model (*31*), which incorporates geometric constraints on local neurite orientation distributions alongside biophysical constraints on intra-neurite, extra-neurite, and isotropic diffusion compartments.

Although these constraints limit the range of plausible tissue configurations, distinct parameter combinations can produce similar diffusion signals and failures (*37, 38*). We therefore employed simulation-based inference (*36*) to analysis posterior distributions over microstructural parameters, capturing posterior uncertainty and parameter dependencies that conventional point-estimate fitting (*41*) does not explicitly represent.

To assess microstructural inference under these constraints, we evaluated five SBI estimators and selected sequential neural posterior estimation (SNPE-C) (*42*) for whole-brain inference (table S1). Across 500 independent tests, posterior-mode recovery errors for orientation dispersion index (ODI), intracellular volume fraction (ICVF), and isotropic volume fraction (ISOVF) were centered near zero, whereas orientation recovery was less reliable. Joint and marginal posterior distributions further revealed uncertainty and dependencies among microstructural parameters (fig. S1). Applied to in vivo diffusion MRI, SNPE-C produced posterior-mean estimates of ODI, ICVF, and ISOVF across the brain (Fig. 1; fig. S2A). Valid posterior summaries were obtained for 247,118 of 276,048 analyzed voxels (89.52%), with additional quality-control and noise-sensitivity analyses reported in the supplementary materials (fig. S2B; fig. S3).

Together, these results establish an uncertainty-aware characterization of brain microstructure within a geometrically and biophysically constrained model. However, the NODDI–Watson model (*31*) operates at the voxel scale, where diffusion signals reflect contributions from multiple neurites and tissue compartments. Consequently, the inferred posterior uncertainty cannot be uniquely attributed to microscopic geometric organization, as it may also reflect contributions from multiple neurites, model degeneracy, or measurement noise. Furthermore, the Watson orientation distribution does not incorporate hyperbolic geometry, and this analysis does not directly establish hyperbolicity in brain microstructure. Nevertheless, these findings provide a perspective for investigating geometric principles across biological and artificial neural systems, motivating future exploration of microstructural models incorporating hyperbolic geometric constraints. We next examine curvature-controlled hyperbolic interventions in the latent space of a pretrained MRI generative model, followed by comparisons of Euclidean and hyperbolic embeddings of a diffusion MRI-derived structural connectome.

### II: Curvature-controlled hyperbolic intervention in MRI generative models

Recent studies have demonstrated that hyperbolic geometry better captures hippocampal population representations than Euclidean geometry and offers computational advantages for spatial encoding and associative memory (*20, 28*). In parallel, hyperbolic geometry has been increasingly explored in the machine learning community to represent hierarchical relationships and complex structures (*17–19*). Building on denoising diffusion generative models, which allow intermediate latent states to be tracked throughout the denoising process (*43, 44*), we developed Euclidean and curvature-controlled hyperbolic interventions in the latent space of our pretrained MRI generative model (*39*) to investigate their effects on learned representations and synthesized MRI contrasts (Fig. 2). All model parameters, denoising settings, and MRI signal-generation equations were retained from the pretrained model (*39*); only the latent geometric interventions were varied. This controlled design allowed us to attribute differences in latent trajectories and MRI outputs to geometric interventions rather than changes in model architecture, parameters, or physical decoding.

To establish stable and comparable hyperbolic interventions, we developed an endpoint-matching procedure that calibrated hyperbolic interventions to match the terminal latent displacement of the Euclidean reference (Methods). Across 16 independent Gaussian-noise seeds for deterministic DDIM sampling, we tested eight curvature magnitudes from *c* = 0 to *c* = 2 (*K* = −*c*), with all 128 seed–curvature conditions satisfying the prespecified 0.25% tolerance (fig. S4). Despite matched terminal displacement, hyperbolic interventions produced distinct reverse-diffusion trajectories that varied systematically with curvature (fig. S4). We next examined how these curvature-dependent interventions influenced MRI representations and synthesized image contrasts. The pretrained model generated three tissue-property maps: proton density (PD), *T*_1_, and *T*_2_, from which T1-weighted

MPRAGE, T2-weighted spin-echo, and FLAIR images were synthesized using fixed MRI signal equations (Methods; fig. S5). Normalized to the corresponding Euclidean intervention, hyperbolic–Euclidean differences increased monotonically with curvature across all six MRI outputs and 16 Gaussian-noise seeds (fig. S4; data S1).

These findings demonstrate that curvature-controlled hyperbolic interventions provide a stable and effective means of investigating latent representations and downstream MRI outputs. With model parameters and MRI signal-generation equations fixed and terminal displacement magnitudes matched, hyperbolic–Euclidean differences increased monotonically with curvature magnitude across all six MRI outputs. This intervention-based approach provides a foundation for future investigations of artificial neural networks built directly upon hyperbolic geometry. Having examined geometric constraints in brain microstructure and curvature-controlled geometric interventions in latent representations, we next investigated whether hyperbolic geometry better captures structural connectivity at whole-brain and regional scales than Euclidean geometry.

### III: Hyperbolic embeddings of the diffusion MRI-derived connectome

Diffusion MRI has enabled the reconstruction of large-scale structural neural networks, typically represented by white-matter connections between anatomically defined regions (*45–48*). Extending our geometric investigation from MRI generative models to biological neural networks, we analyzed diffusion MRI-derived structural connectomes using FSL for preprocessing (*40*), BEDPOSTX for fiber-orientation estimation (*32*), and PROBTRACKX2 for probabilistic tractography (*33, 49*). Human Connectome Project (HCP) data (*48*) were explored during methodological development, while the analyses reported here used data from a participant at TUM University Hospital (*50*).

For geometric analysis, we constructed two voxelwise graphs from BEDPOSTX fiber-orientation estimates, connecting neighboring voxel–orientation components according to spatial adjacency and directional compatibility. The orientation-supported graph contained 147,840 nodes and 238,809 edges. Applying an additional posterior-uncertainty constraint (95th-percentile angular deviation ≤ 45^°^) yielded a more restrictive graph containing 84,328 nodes and 133,750 edges. The median ratios of graph shortest-path distances to straight-line anatomical distances were 1.39 and 1.54, respectively.

At the whole-brain level, we compared three-dimensional Euclidean and hyperbolic embeddings (*51, 52*) of structural shortest-path distances. Across eight landmark sizes (64–1,024), eight spatial sampling seeds, and both graph constructions, we performed 128 paired comparisons using held-out distances. Hyperbolic embeddings achieved lower normalized root-mean-square error (nRMSE) in all 128 comparisons (data S2). At 1,024 landmarks, mean nRMSE decreased from 0.0835 to 0.0701 in the orientation-supported graph (16.0% reduction), and from 0.1063 to 0.0839 in the uncertainty-constrained graph (21.1% reduction). These findings demonstrate that hyperbolic embeddings more accurately reconstruct diffusion-derived structural path distances than matched Euclidean embeddings across both graph constructions.

We next examined whether the hyperbolic advantage extended to individual anatomical regions defined by the AAL2 atlas (*53*). After registering diffusion MRI-derived connectivity to T1-weighted anatomical space using ANTs (*54*), 78 of 120 regions met the evaluation criteria. Across three randomized train–test partitions per region, hyperbolic embeddings achieved lower reconstruction error in 222 of 234 paired comparisons and lower mean error in 75 of 78 regions (table S2). Mean nRMSE decreased from 0.1061 to 0.0787, with a mean paired relative reduction of 26.4% (data S3). In representative region 76, hyperbolic embeddings reduced nRMSE from 0.1279 to 0.0851 (33.4%; Fig. 3).

Together, these results demonstrate that three-dimensional hyperbolic embeddings more accurately reconstruct diffusion-derived structural shortest-path distances than matched Euclidean embeddings across both whole-brain and regional connectomes, with consistent advantages across sampling scales, fiber-orientation constraints, and anatomical regions (table S2, data S2, data S3). Considered alongside our investigations of geometric constraints and posterior uncertainty in brain microstructure and curvature-controlled interventions in generative models, these findings bring together three complementary lines of evidence to address whether biological and artificial neural networks share common geometric principles, and whether hyperbolic geometry can deepen our understanding of brain organization and guide future advances in artificial intelligence.

## Discussion

Our study investigates geometric principles at the interface of neuroscience and artificial intelligence through three complementary MRI-based computational experiments. At the microstructural scale, simulation-based probabilistic inference revealed posterior uncertainty and parameter dependencies despite constraints on neurite orientation and tissue compartments. In MRI generative models, curvature-controlled hyperbolic interventions altered latent trajectories and downstream MRI outputs under fixed model parameters and matched terminal displacement. At the voxelwise whole-brain scale, hyperbolic embeddings reconstructed diffusion MRI-derived connectome distances more accurately than Euclidean embeddings in three dimensions. These findings collectively highlight complementary roles of geometry in the study of biological and artificial neural systems, motivating further investigation into whether hyperbolic geometric principles may be shared by both.

Despite our progress in investigating geometric principles at the interface of neuroscience and artificial intelligence, several conceptual and methodological questions remain unresolved. First, although the NODDI–Watson microstructure model incorporates geometric constraints on local fiber-orientation distributions, it does not explicitly incorporate hyperbolic geometry. Developing biophysical microstructure models that incorporate hyperbolic geometric constraints therefore warrants further investigation. Second, our curvature-controlled interventions were deliberately performed in the latent space of a pretrained MRI generative model with frozen parameters and matched terminal displacement magnitudes, allowing geometric effects to be investigated independently of changes in network weights or physical decoding. However, these interventions do not establish that the underlying machine learning network intrinsically learns hyperbolic representations. We are further developing machine-learning models that explicitly incorporate hyperbolic geometry into their architectures and learning processes. Third, our structural connectivity analysis was based on voxelwise diffusion MRI-derived graphs. Because individual MRI voxels contain multiple neuronal fiber populations, these reconstructions cannot resolve individual neuronal connections or synaptic organization. Furthermore, the accuracy of three-dimensional hyperbolic embeddings does not establish the intrinsic hyperbolic geometry of biological neural networks. Whether these advantages persist across higher embedding dimensions, neuron-resolved connectomes and species remains an important question.

From a neuroscience perspective, investigating geometric principles across biological scales requires integrating structural, functional, and metabolic measurements from diverse neural systems. At the microscale, the adult hermaphrodite *Caenorhabditis elegans*, comprising only 302 neurons, provides a tractable model organism with an electron microscopy-reconstructed synaptic connectome (*55, 56*) and brain-wide functional neural activity recordings using GCaMP (*57, 58*). At the mesoscale, larval zebrafish provides a vertebrate model with more complex neural circuitry, including a pallium sharing evolutionarily conserved features with the mammalian cortex (*59*). Importantly, cellular-resolution connectomics (*60, 61*) and whole-brain GCaMP imaging (*62, 63*) provide complementary measurements of structural connectivity with neural activity. At the macroscale, reconstructing the complete human brain at single-neuron and synaptic resolution remains experimentally and computationally challenging. Nevertheless, diffusion MRI-derived structural connectivity and PET-derived metabolic measurements provide perspectives on the organization of human brain networks (*50, 64*). Therefore, integrating electron microscopy-derived structural connectomes with GCaMP-based neural activity recordings at the microscale and mesoscale, together with MRI and PET measurements at larger scales, would enable systematic comparisons of structural, functional, and metabolic organization in hyperbolic spaces. In parallel, ongoing developments in hyperbolic network embeddings and geometrical congruence analysis provide computational tools for investigating latent network geometry and its relationship to neural topology (*13, 29*). Building on these opportunities, our MRI-based findings, and evidence from previous studies (*14, 16, 20–23, 65*), we propose the Multiscale Hyperbolic Brain Hypothesis, which posits that hyperbolic geometric principles may organize biological neural systems across scales (Table 1A). Beyond the structural connectivity findings reported here (Fig. 3), this hypothesis extends to tissue microstructure, neural representations, functional activity, and metabolic dynamics, suggesting a potentially shared geometric principle across biological scales. Ultimately, the critical test is whether hyperbolic geometry captures a reproducible principle of neural organization across subjects, species, circuits, and biological scales, rather than merely providing a better geometric embedding method.

From an artificial intelligence perspective, understanding the geometric organization of biological neural systems may provide a new paradigm for designing artificial neural networks. Modern machine learning models have achieved remarkable performance, yet most of them still rely on backpropagation, large training datasets, and extensive optimization to acquire task-specific capabilities. In contrast, humans can acquire and generalize novel concepts from remarkably few examples (*66, 67*), while larval zebrafish can adapt their collective social behavior within tens of trials (*68, 69*). These observations motivate further investigation of biological learning rules underlying learning efficiency and adaptive flexibility. Hebbian learning and activity-dependent local synaptic plasticity are well-established mechanisms of learning in biological neural systems (*70–73*). Inspired by these principles, recent studies have explored biologically informed learning rules and adaptive architectures as alternatives or complements to backpropagation-based optimization (*6, 7*). In parallel, growing evidence for hyperbolic geometry in biological neural systems (*14, 20, 23, 28*), together with advances in hyperbolic machine learning (*17–19, 27*), suggests opportunities for integrating geometric principles with biological learning rules. Building on these developments, our MRI-based findings, and the proposed Multiscale Hyperbolic Brain Hypothesis, we introduce Hyperbolic Neural-AI as a potential paradigm for artificial intelligence that integrates hyperbolic geometry with biological learning principles (Table 1B). This framework seeks to exploit the exponential volume growth of hyperbolic space to represent hierarchical and complex network structures, while incorporating Hebbian local plasticity, activity-dependent adaptation, and sparse neural activation into artificial neural architectures. Whether such integration can improve learning efficiency, generalization, and adaptive flexibility compared with conventional neural networks remains an important direction for future validation.

In conclusion, neuroscience and artificial intelligence have evolved through a longstanding reciprocal exchange of ideas. In this study, we addressed a fundamental question: what geometric principles, if any, are shared by biological and artificial neural networks? Building on our three complementary MRI-based analyses and recent studies, we propose the Multiscale Hyperbolic Brain Hypothesis as a testable framework for investigating geometric organization across biological scales. We further extend this hypothesis toward Hyperbolic Neural-AI, a proposed machine-learning paradigm that integrates hyperbolic geometry with biological learning rules. Testing these ideas across species and biological scales, and evaluating the proposed artificial neural architectures, may reveal whether common geometric principles can deepen our understanding of biological intelligence and guide future advances in artificial intelligence.

## Acknowledgments

We thank Igor Yakushev and Yifan Mayr (TUM University Hospital, Technical University of Munich) for sharing PET and MRI datasets and providing guidance on FSL-based structural connectome reconstruction; Saad Jbabdi and Hossein Rafipoor (Wellcome Centre for Integrative Neuroimaging, University of Oxford) for guidance on diffusion MRI microstructural modeling and for sharing MRI datasets; Nassir Navab, Sven Lüpke, Yousef Yeganeh, and Azade Farshad (Chair for Computer Aided Medical Procedures, Technical University of Munich) for guidance on machine learning and for sharing the pretrained MRI generative model; Florian Engert and Roy Harpaz (Department of Molecular and Cellular Biology, Harvard University) for guidance on neural dynamics and computational modeling; and Carlo Vittorio Cannistraci and Thomas Adler (Center for Complex Network Intelligence, Tsinghua University) for valuable discussions on hyperbolic geometry and complex networks. D.Z. also acknowledges the academic exchange at Saint Petersburg State University, which helped shape the geometric perspective underlying this research.

## Funding

This research received no dedicated grant funding. D.Z. was financially supported by his mother, Ms. Guiqin Wang. Harvard University, the University of Oxford, and the Technical University of Munich provided institutional support through access to research facilities, computational resources, and datasets.

## Author contributions

D.Z.: Conceptualization, Methodology, Software, Investigation, Formal analysis, Validation, Data curation, Visualization, Project administration, Writing–original draft, Writing–review & editing.

## Competing interests

There are no competing interests to declare.

## Data and code availability

Four neuroimaging data sources contributed to this study: diffusion MRI data provided by Saad Jbabdi and Hossein Rafipoor at Oxford FMRIB, University of Oxford (*74*); PET and MRI data provided by Igor Yakushev and Yifan Mayr at TUM University Hospital, Technical University of Munich (*50*); and the OASIS-3 (*75*) and Human Connectome Project (HCP) (*48*) datasets. The Oxford data were used for microstructural posterior inference, and data from one TUM participant were used for structural connectome analysis. OASIS-3 was used to train the MRI synthesis model, while HCP data were explored during methodological development. The project code repository is available at https://github.com/ding9858/Hyperbolic_NeuroAI, with an released version on Zenodo at https://doi.org/10.5281/zenodo.24416077. Access to restricted participant imaging data is subject to institutional approval and applicable data-use agreements. No physical materials were generated in this work.

## Supplementary materials

Methods

Figs. S1 to S5

Tables S1 to S2

References (*76-79*)

Data S1 to S3

## Supplementary Materials

### Methods

We investigated geometric principles in biological and artificial neural systems through three complementary MRI-based computational analyses: probabilistic inference of brain tissue microstructure, curvature-controlled interventions in a pretrained MRI diffusion model, and Euclidean–hyperbolic comparisons of structural connectome geometry. The analyses used independent neuroimaging datasets.

#### Diffusion MRI microstructure modeling and probabilistic inference

A preprocessed multi-shell diffusion MRI dataset (*74*) was used for brain tissue microstructure inference. For each voxel *i*, the diffusion-weighted signal was normalized by the mean non-diffusion-weighted (*b* = 0) signal:

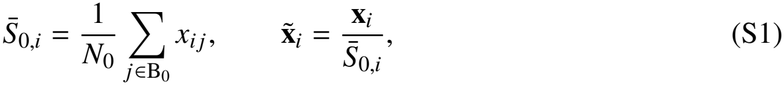

where B_0_ denotes the indices of *b* = 0 measurements and *N*_0_ their number. We modeled the normalized diffusion signal using the neurite orientation dispersion and density imaging (NODDI) framework (*31*), which comprises intra-neurite, extra-neurite, and isotropic free-water compartments, with fiber-orientation dispersion represented by a Watson distribution. The normalized diffusion signal is expressed as:

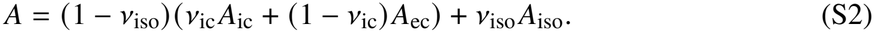

Here, *ν*_ic_ denotes the intra-cellular volume fraction within the non-CSF tissue, whereas *ν*_iso_ represents the isotropic CSF volume fraction. The signals *A*_ic_, *A*_ec_, and *A*_iso_ correspond to the three diffusion environments. The intra-cellular compartment models diffusion within neurites as sticks, allowing only longitudinal diffusion. The extra-cellular compartment describes hindered, anisotropic Gaussian diffusion around neurites. The CSF compartment represents isotropic free-water diffusion. Their respective normalized signals are:

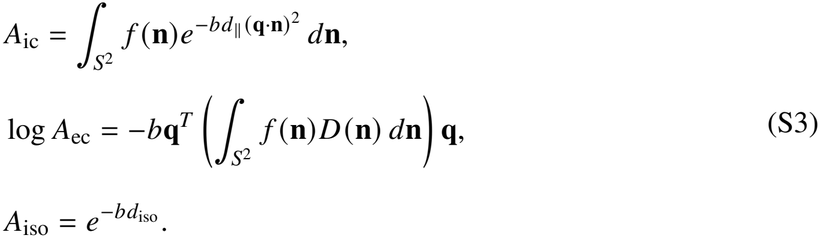

Here, *b* is the diffusion-weighting factor, **q** is the diffusion gradient direction, and **n** denotes a neurite orientation. The intrinsic diffusivity *d*_∥_ characterizes diffusion along neurites, while *d*_iso_ specifies the isotropic diffusivity of CSF. The extra-cellular diffusion tensor *D*(**n**) is cylindrically symmetric, with principal direction **n** and perpendicular diffusivity constrained by the tortuosity relationship *d*_⊥_ = *d*_∥_ (1 − *ν*_ic_). Neurite orientations are described by the Watson distribution,

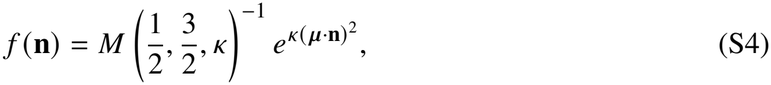

where μ denotes the mean neurite orientation, *κ* controls orientation concentration, and *M* is the confluent hypergeometric function.

Based on the adopted NODDI–Watson model, we defined a seven-dimensional parameter vector for simulation-based inference (SBI):

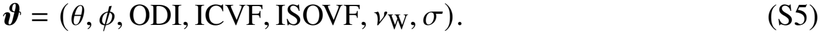

Here, (*θ, ϕ*) specify the mean neurite orientation, ODI denotes orientation dispersion, ICVF and ISOVF represent the intracellular and isotropic volume fractions, respectively, *ν*_W_ denotes the Watson-bundle weight, and *σ* is the observation noise standard deviation. Parameters were sampled independently from uniform priors over bounded ranges:

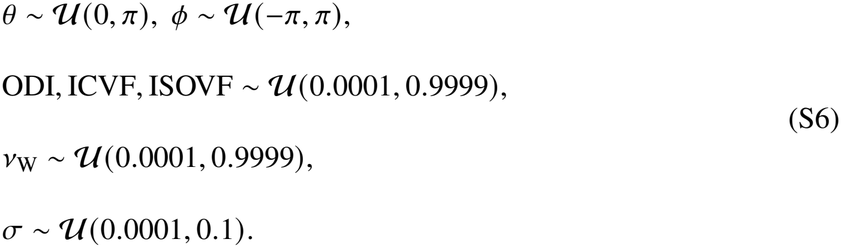

Synthetic diffusion signals were generated using the empirical acquisition scheme, with independent additive Gaussian noise *ϵ* _*j*_ ∼ N (0, *σ*^2^). Of 30,000 simulated parameter–signal pairs, 29 contained non-finite values and were excluded, leaving 29,971 valid simulations for neural posterior estimation.

Bayesian inference characterizes uncertainty in model parameters through the posterior distribution:

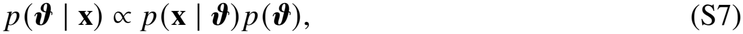

where *p* (***ϑ***) is the prior and *p* (**x** | ***ϑ***) is the likelihood. Because the likelihood of the NODDI–Watson simulator is not analytically tractable, we employed simulation-based inference (SBI) (*36*), which learns probabilistic representations from simulated parameter–signal pairs. Three classes of neural estimators were considered:

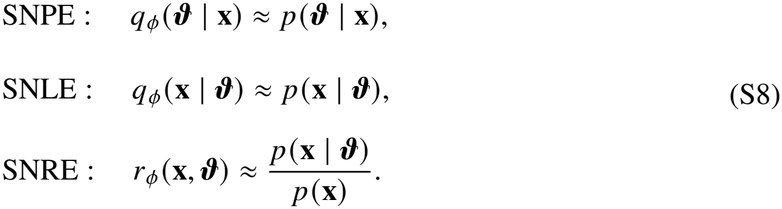

Here, SNPE directly approximates the posterior, SNLE estimates the likelihood, and SNRE learns the likelihood-to-evidence ratio. We evaluated five estimators: SNPE-A (*76*), SNPE-C (*42*), SNLE (*77*), SNRE (*78*), and BNRE (*79*). Conventional microstructure estimation was performed using the brute2fine fitting procedure implemented in Dmipy (*41*).

To compare the SBI estimators, all five were trained on the same 29,971 valid parameter–signal pairs. SNPE-A and SNPE-C enabled direct posterior sampling, whereas SNLE, SNRE, and BNRE used vectorized slice Markov chain Monte Carlo. Training convergence and the wall-clock time required to generate 100 posterior samples were recorded for each estimator (table S1).

Posterior distributions were evaluated using empirical and synthetic diffusion signals. For a representative empirical voxel, 100 posterior samples were drawn, and their componentwise mean was passed through the forward model to compare reconstructed and observed signals. Posterior marginals and pairwise parameter dependencies were examined using pairplots. For synthetic validation, the generating parameters were:

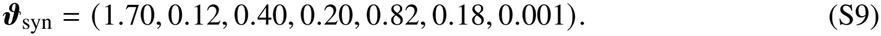

A corresponding diffusion signal was simulated, and 10,000 posterior samples per estimator were used to assess posterior distributions against the known parameter values. Parameter recovery was further assessed using 500 independent simulated test observations excluded from training, with 500 posterior samples per observation. Non-finite simulations were resampled, and invalid posterior outputs were excluded. Marginal posterior modes were estimated by Gaussian kernel density estimation on 1,000 evaluation points. Signed recovery errors were defined as:

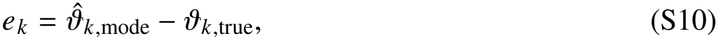

where *k* indexes the seven parameters. Recovery-error distributions were evaluated for all parameters, with ODI, ICVF, and ISOVF as the primary microstructural outcomes (Figure 1). Based on computational efficiency and empirical performance (figure S1), SNPE-C was selected for subsequent whole-brain inference.

The selected SNPE-C estimator was applied independently to normalized diffusion signals within the empirical brain mask. For each voxel *i*, 100 posterior samples were drawn and averaged to obtain voxelwise parameter estimates:

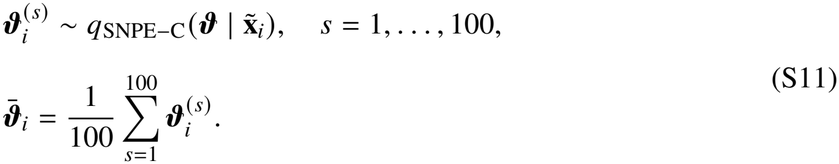

Posterior-mean maps of ODI, ICVF, and ISOVF were reconstructed in the original image space (figure S2 A).

Quality control identified voxels with invalid normalized signals, posterior-sampling exceptions, or non-finite posterior. These conditions were combined into a voxelwise failure mask:

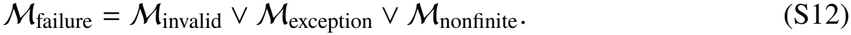

Failed voxels were excluded from the posterior-mean maps and retained in a separate quality-control image (figure S2 B).

For conventional comparison, the same NODDI–Watson model was fitted using the Dmipy brute2fine optimization procedure, processing masked voxels in batches of 5,000. Conventional ODI, ICVF, and ISOVF estimates were reconstructed in image space and compared with the corresponding SBI posterior-mean maps using matched parameter-specific display ranges (figure S2 A).

To assess the sensitivity of microstructural inference to observation noise and the robustness of its spatial estimates, we repeated SBI inference with the Gaussian noise standard deviation fixed at

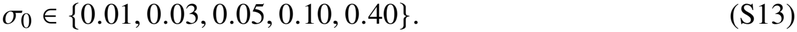

For each noise level, inference was performed on the first 10,000 mask-indexed voxels. Posterior-mean maps of ODI, ICVF, and ISOVF were reconstructed in image space and compared using matched parameter-specific display ranges (figure S3). The highest noise level served as an extreme-noise stress test.

#### Curvature-controlled geometric interventions in latent representations

To investigate the stability and controllability of hyperbolic interventions in learned multimodal brain MRI representations, we pretrained a physics-informed latent diffusion model (phy-LDM) (*39*). The model combines a multimodal variational autoencoder with latent diffusion to generate three quantitative tissue-property maps: proton density (PD), longitudinal relaxation time (*T*_1_), and transverse relaxation time (*T*_2_). These maps are subsequently transformed into T1-weighted MPRAGE, T2-weighted spin-echo (SE), and FLAIR images using physics-informed MRI signal models. The pretrained encoder, diffusion U-Net, and decoder were kept frozen throughout our experiments. The MRI signal intensity at spatial location **x** was computed from the tissue properties and acquisition parameters using:

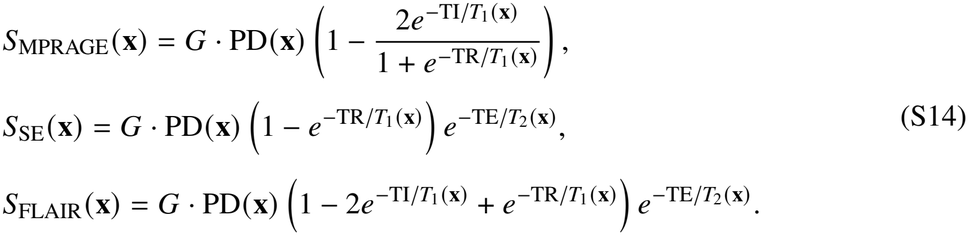

Here, TE, TR, and TI denote echo time, repetition time, and inversion time, respectively. The scanner gain was fixed at *G* = 1, following our pretrained phy-LDM implementation (*39*).

To examine the evolution of learned multimodal brain MRI representations, we employed deterministic denoising diffusion implicit model (DDIM) sampling (*43*) with 50 reverse diffusion steps. For a representative sampling seed, we quantified the latent *L*_2_ displacement of each intervention relative to the unmodified reference (*E*_0_), together with the stepwise *L*_2_ distance between the endpoint-matched hyperbolic and Euclidean trajectories (figure S4 A, B). Starting from Gaussian noise, the frozen diffusion U-Net iteratively predicted the noise component, and the DDIM scheduler updated the latent representation at each step:

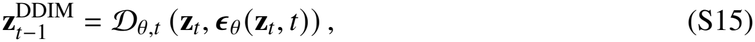

where **z**_*t*_ denotes the latent representation at diffusion step *t*, ***ϵ*** _*θ*_ the frozen noise-prediction network, and D_*θ,t*_ the deterministic DDIM transition operator. We recorded the complete 50-step latent trajectory to characterize its evolution and evaluate subsequent Euclidean and hyperbolic interventions. All interventions were applied after the native DDIM update and before the next denoising step, without modifying the pretrained network or sampling scheduler.

We considered three intervention conditions: unmodified DDIM sampling (*E*_0_), Euclidean latent drifting (*E*), and hyperbolic latent drifting (*H*), defined after each native DDIM transition as

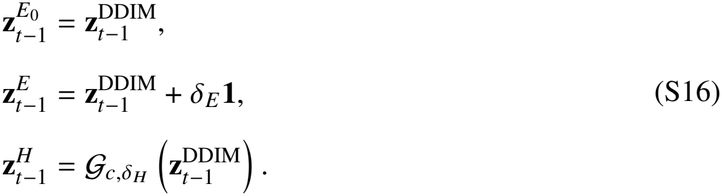

Here, *δ*_*E*_ = 5 × 10^−4^ denotes the fixed Euclidean drift magnitude applied uniformly across all latent coordinates, while 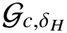 denotes the curvature-dependent hyperbolic intervention operator defined below.

For hyperbolic latent drifting, we represented each local latent vector in a *d*-dimensional hyperbolic space of constant sectional curvature −*c*, where *c* > 0. We adopted the Poincaré coordinate representation (*17, 18*)

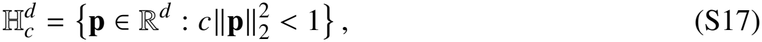

where **p** denotes a point in the *d*-dimensional Poincaré ball, *c* > 0 specifies the magnitude of negative curvature, and ∥ · ∥_2_ denotes the Euclidean norm. Equipped with the conformal Riemannian metric:

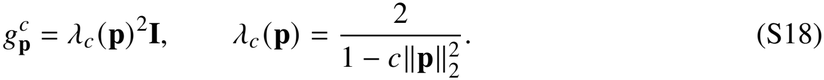

where 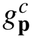 denotes the Riemannian metric at **p**, λ_*c*_ (**p**) is the conformal factor, and **I** is the *d* × *d* identity matrix. This metric defines the intrinsic hyperbolic geometry, distinguishing it from the Euclidean geometry of the native latent representation.

To map between Euclidean tangent vectors and hyperbolic coordinates, we used the exponential and logarithmic maps at the origin paper (*18*). The exponential map projects tangent vectors onto the Poincaré ball, whereas the logarithmic map provides the inverse transformation:

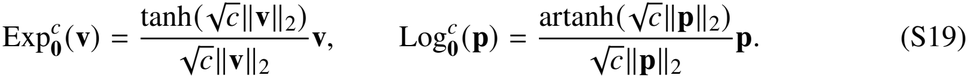

To perform geometric updates away from the origin, we used Möbius addition, the hyperbolic analogue of Euclidean vector addition, defined as:

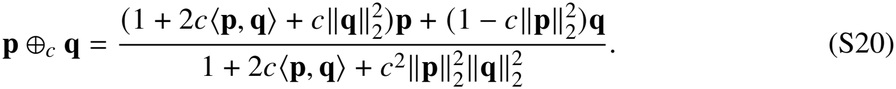

where 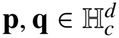 denote two points in the Poincaré ball, and ⟨·, ·⟩ is the Euclidean inner product.

The Riemannian exponential map extends these operations to an arbitrary point 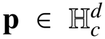, mapping a tangent vector **v** at **p** to a point along the corresponding hyperbolic geodesic (*18*):

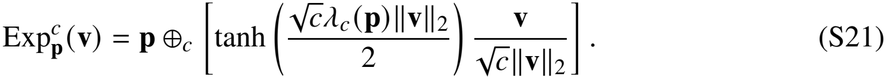

These Riemannian operations enabled hyperbolic latent interventions through three sequential steps: mapping native DDIM latent vectors into hyperbolic space, applying a parallel-transported tangent-space drift along the hyperbolic manifold, and mapping the updated points back to native latent coordinates.

The complete Riemannian update pipeline for each local latent vector is summarized as follows:

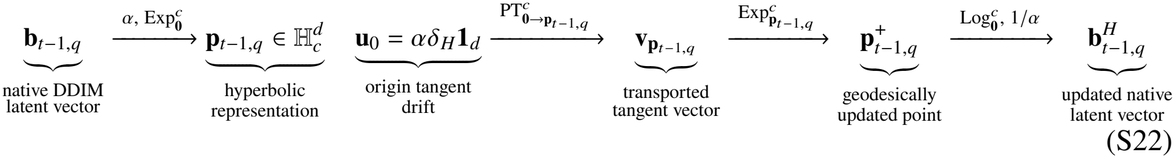

For each native DDIM output, **b**_*t*−1,*q*_ ∈ R^*d*^ denotes the latent channel vector at spatial location *q*, where *q* indexes spatial positions in the latent tensor and *d* is the number of latent channels. We first applied a fixed coordinate scaling factor α = 0.2 to map each vector into hyperbolic space:

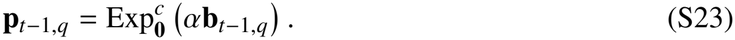

We defined a uniform tangent-space drift **u**_0_ = α*δ*_*H*_**1**_*d*_ at the origin, where *δ*_*H*_ denotes the per-coordinate hyperbolic drift and **1**_*d*_ is the *d*-dimensional all-ones vector. This drift was parallel transported from the origin to the current hyperbolic point **p**_*t*−1,*q*_

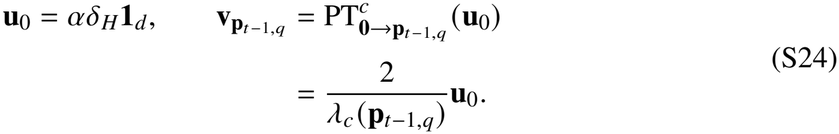

Here, 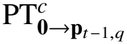 denotes parallel transport along the hyperbolic geodesic from the origin to **p**_*t*−1,*q*_, preserving the Riemannian norm of the tangent vector. The parallel-transported tangent vector was then used to update the current hyperbolic point along a geodesic through the Riemannian exponential map:

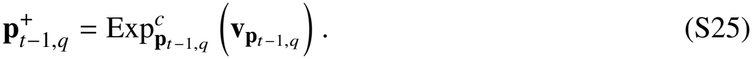

Finally, the updated hyperbolic point was mapped back to the native Euclidean latent coordinates using the logarithmic map at the origin and inverse coordinate scaling:

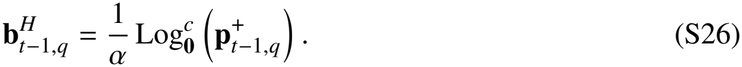

The updated local vectors were reassembled into the latent tensor 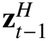 and supplied to the next DDIM step. This procedure introduced curvature-dependent geometric interventions into the sampling trajectory without modifying the pretrained encoder, diffusion U-Net, decoder, or DDIM scheduler. To evaluate the stability and controllability of curvature-dependent geometric interventions, we performed endpoint-matched Euclidean–hyperbolic comparisons while keeping the pretrained model and sampling configuration fixed. Because identical drift magnitudes do not necessarily produce equal terminal latent displacements after repeated DDIM updates, we calibrated the hyperbolic drift to match the Euclidean reference displacement within a relative tolerance of 0.25%. This procedure controlled the magnitude of terminal displacement without constraining the intervention trajectories or final latent coordinates, allowing geometric intervention effects to be examined independently of changes in model training, architecture, or MRI signal generation. We evaluated 16 independent Gaussian-noise seeds (*s* = 0, …, 15) across multiple curvature conditions. For each seed, the unmodified (*E*_0_), Euclidean (*E*), and hyperbolic (*H*) conditions shared identical initial Gaussian noise. At *c* = 1, we quantified the terminal displacement mismatch before and after endpoint matching across the 16 seeds, together with the recovered hyperbolic displacement expressed as a percentage of the Euclidean reference (figure S4 C, D).

For each seed, we defined the reference displacement as the Euclidean distance between the final latent states of the Euclidean intervention and the unmodified DDIM trajectory:

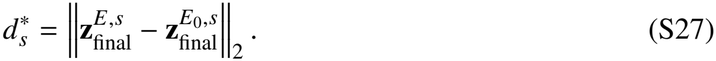

Here, 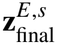 and 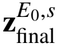denote the terminal latent tensors generated under the Euclidean and unmodified conditions, respectively, using the same initial noise seed *s*. The Euclidean drift magnitude was fixed at *δ*_*E*_ = 5 × 10^−4^, providing a consistent reference intervention across seeds. For each seed *s* and positive curvature parameter *c*, we independently calibrated the hyperbolic drift magnitude to reproduce the corresponding reference displacement:

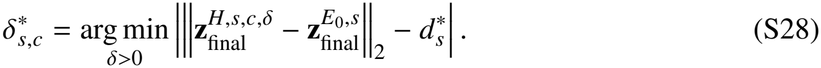

Here, 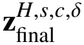 denotes the terminal latent tensor obtained under hyperbolic intervention with seed *s*, curvature −*c*, and drift magnitude *δ*. The optimal dose 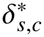 was defined as the value that minimized the absolute difference between the hyperbolic terminal displacement and the Euclidean reference displacement.

To determine the endpoint-matched hyperbolic drift magnitude, we evaluated nine curvature parameters, *c* ∈ {0, 0.25, 0.50, 0.75, 1.00, 1.25, 1.50, 1.75, 2.00}, across the 16 sampling seeds. The *c* = 0 condition served as the Euclidean-limit control, whereas the eight positive values specified hyperbolic spaces with sectional curvature −*c*. For each seed and positive curvature, we independently calibrated the hyperbolic drift through a numerical dose search. We first evaluated candidate drift magnitudes within a predefined search interval and computed the signed difference between the resulting hyperbolic terminal displacement and the Euclidean reference displacement (figure S4 E, F). The hyperbolic drift magnitude was then refined using bisection to identify a calibrated dose that minimized the absolute terminal displacement error. We quantified endpoint-matching accuracy using the relative terminal displacement error:

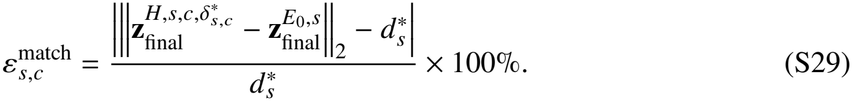

This metric expresses the terminal displacement mismatch as a percentage of the Euclidean reference displacement. Endpoint matching controlled the magnitude of terminal latent displacement relative to the unmodified reference (*E*_0_), while allowing distinct latent trajectories under Euclidean and hyperbolic interventions. We further assessed endpoint-matching stability across the 16 sampling seeds and nine curvature conditions using the predefined 0.25% relative error tolerance. All 128 curvature–seed combinations satisfied this criterion, demonstrating reproducible terminal displacement control across the tested curvature range (figure S4 G).

Finally, to characterize the spatial effects of geometric interventions, we compared six generated MRI outputs: proton density (PD), longitudinal relaxation time (*T*_1_), transverse relaxation time (*T*_2_), T1-weighted MPRAGE, T2-weighted spin-echo (SE), and FLAIR. For each output and spatial location **x**, we computed three pairwise difference maps between the unmodified (*E*_0_), Euclidean (*E*), and endpoint-matched hyperbolic (*H*) conditions:

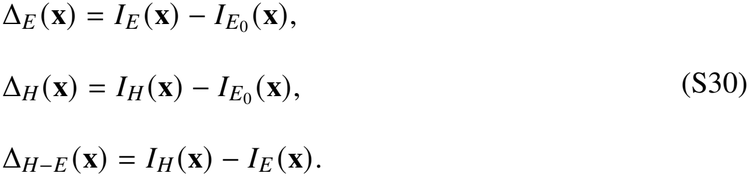

Here, 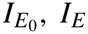, and *I*_*H*_ denote the MRI outputs generated from identical initial Gaussian noise under the three conditions, with *H* evaluated at its calibrated drift magnitude. The first two maps quantify intervention-induced spatial changes relative to the unmodified reference, whereas the third directly measures the spatial differences between Euclidean and hyperbolic interventions at matched terminal latent displacement magnitudes (figure S5).

### Structural connectome reconstruction and hyperbolic embedding

Structural connectivity was reconstructed from human diffusion MRI using the FMRIB Software Library (FSL) (*40*). Bayesian Estimation of Diffusion Parameters Obtained using Sampling Techniques (BEDPOSTX) (*32*) was used to estimate voxelwise posterior distributions of fiber orientations and associated volume fractions, accounting for uncertainty in local neural fibers. Probabilistic tractography was performed using PROBTRACKX2 (*33*), with white-matter and gray-matter masks defining the seed and target domains, respectively. The resulting outputs included a voxelwise connectivity matrix (fdt_matrix3.dot), corresponding voxel-coordinate tables, and a tract-density image (fdt_paths.nii.gz).

Anatomical correspondence was established using a co-registered T1-weighted image and the Automated Anatomical Labeling atlas, version 2 (AAL2) (*53*), comprising 120 anatomical regions. The atlas was registered to the T1-weighted anatomical space using Advanced Normalization Tools (ANTs) (*54*). The resulting voxelwise connectivity information and anatomical labels provided the basis for subsequent structural graph construction and regional geometric analyses (Fig. 3).

Voxelwise structural graphs were constructed from the BEDPOSTX fiber-orientation estimates to preserve local directional information and spatial connectivity. Each graph was represented as *G* = (*V, E, w*), where *V* denotes orientation-supported voxel states, *E* denotes connections between spatially neighboring states satisfying local fiber-alignment constraints, and *w* denotes the corresponding physical traversal lengths. Candidate connections were evaluated using the local fiber directions. Edge lengths were defined from the physical displacement between neighboring voxel centers, *w*_*i j*_ = ∥**x** _*j*_ − **x**_*i*_ ∥_2_, where **x**_*i*_ and **x** _*j*_ denote spatial coordinates in millimeters. Connected components were identified for each graph, and geometric analyses were restricted to connected domains with finite path distances.

Pairwise graph geodesic distances were computed using Dijkstra’s shortest-path algorithm:

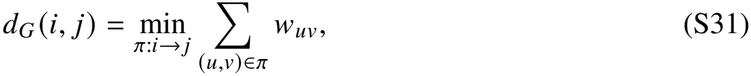

where *π* denotes a path connecting nodes *i* and *j* . Unlike straight-line anatomical distances, these distances reflect the accumulated spatial length of paths constrained by the diffusion-derived orientation graph. The resulting landmark distance matrices provided the common geometric targets for subsequent analyses.

To investigate the geometric representation of structural connectivity, graph geodesic distances were embedded into Euclidean and hyperbolic spaces of matched dimensionality, building on established methods for representing graph structure in hyperbolic geometry (*51,52*). For Euclidean coordinates **y**_*i*_ ∈ R^*d*^, pairwise distances were defined as

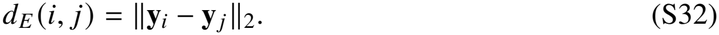

Hyperbolic embeddings were fitted in a space of constant negative curvature *K* < 0, using the hyperboloid model parameterized by spatial coordinates **z**_*i*_ ∈ R^*d*^. With 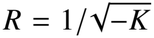, the corresponding geodesic distance was:

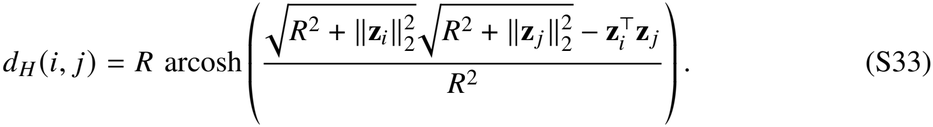

Both models were fitted to identical landmark graph distances by minimizing the mean squared distance reconstruction error over training pairs:

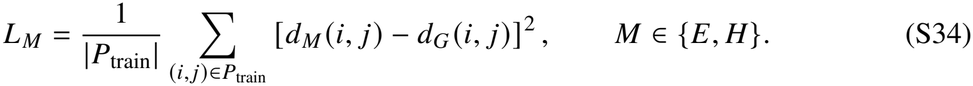

Graph distances were normalized by the median training-pair distance before fitting. The principal comparison used three-dimensional Euclidean (*E*^3^) and hyperbolic (*H*^3^) embeddings. Embedding coordinates were optimized using the L-BFGS-B algorithm, with multiple initializations and selection based on the lowest training loss. Twenty percent of landmark pairs were held out for evaluation, using identical training–test partitions for both geometries. Reconstruction accuracy was quantified by the normalized root-mean-square error,

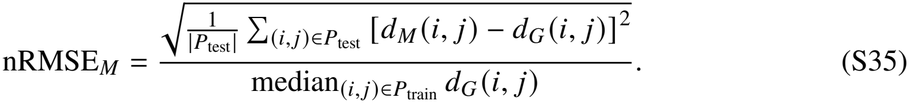

Additional analyses examined matched embedding dimensions (*d* = 3, 5, 8), curvature selection using training data, and structurally rewired graph controls.

Whole-brain geometric analyses were performed using orientation-supported and uncertainty-constrained voxel graphs. Eight landmark-set sizes ranging from 64 to 1,024 voxels were evaluated, with eight independent spatial sampling seeds for each size and graph construction. Pairwise geodesic distances were computed on the corresponding connected graphs, and matched three-dimensional Euclidean (*E*^3^) and hyperbolic (*H*^3^) embeddings were fitted using identical landmarks, distance normalization, optimization procedures, and training–test partitions. This design yielded 128 paired Euclidean–hyperbolic comparisons across graph constructions, landmark-set sizes, and sampling repetitions (data S2).

Regional geometric analyses were performed across the 120 anatomical regions defined by the AAL2 atlas. For each region, an induced subgraph was extracted from the whole brain voxel graph by retaining anatomically assigned nodes and connections whose endpoints belonged to the same region. The largest connected component within each regional subgraph was used to compute region-specific geodesic distances. Up to 128 spatially distinct voxel landmarks were sampled from each regional component, with a minimum of 16 landmarks required for evaluation. Of the 120 AAL2 regions, 78 satisfied the graph-construction and embedding-evaluation criteria across all three partitions. Pairwise geodesic distances were calculated using the complete regional subgraph, including intermediate nodes not selected as landmarks. Three independent random partitions of landmark pairs were generated, each assigning 80% of pairs to training and 20% to testing. Matched three-dimensional Euclidean (*E*^3^) and hyperbolic (*H*^3^) embeddings were fitted using the same landmarks, distance normalization, optimization procedure, and training–test partitions.

Regional geometric performance was quantified using held-out nRMSE and the relative hyperbolic error reduction,

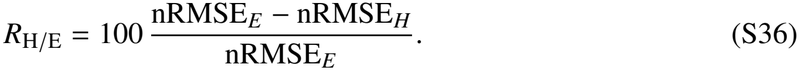

For each region, relative error reductions were averaged across the three train–test partitions. The mean and median regional reductions were then calculated across the 78 evaluable regions. Hyperbolic wins were counted separately for individual partitions and for region-level mean reconstruction errors. RMSE and MAE reductions were calculated from the corresponding mean errors across evaluable regions. The resulting regional reconstructions were used to compare anatomical coordinates with Euclidean and hyperbolic embeddings (data. S3).

**Figure S1:**
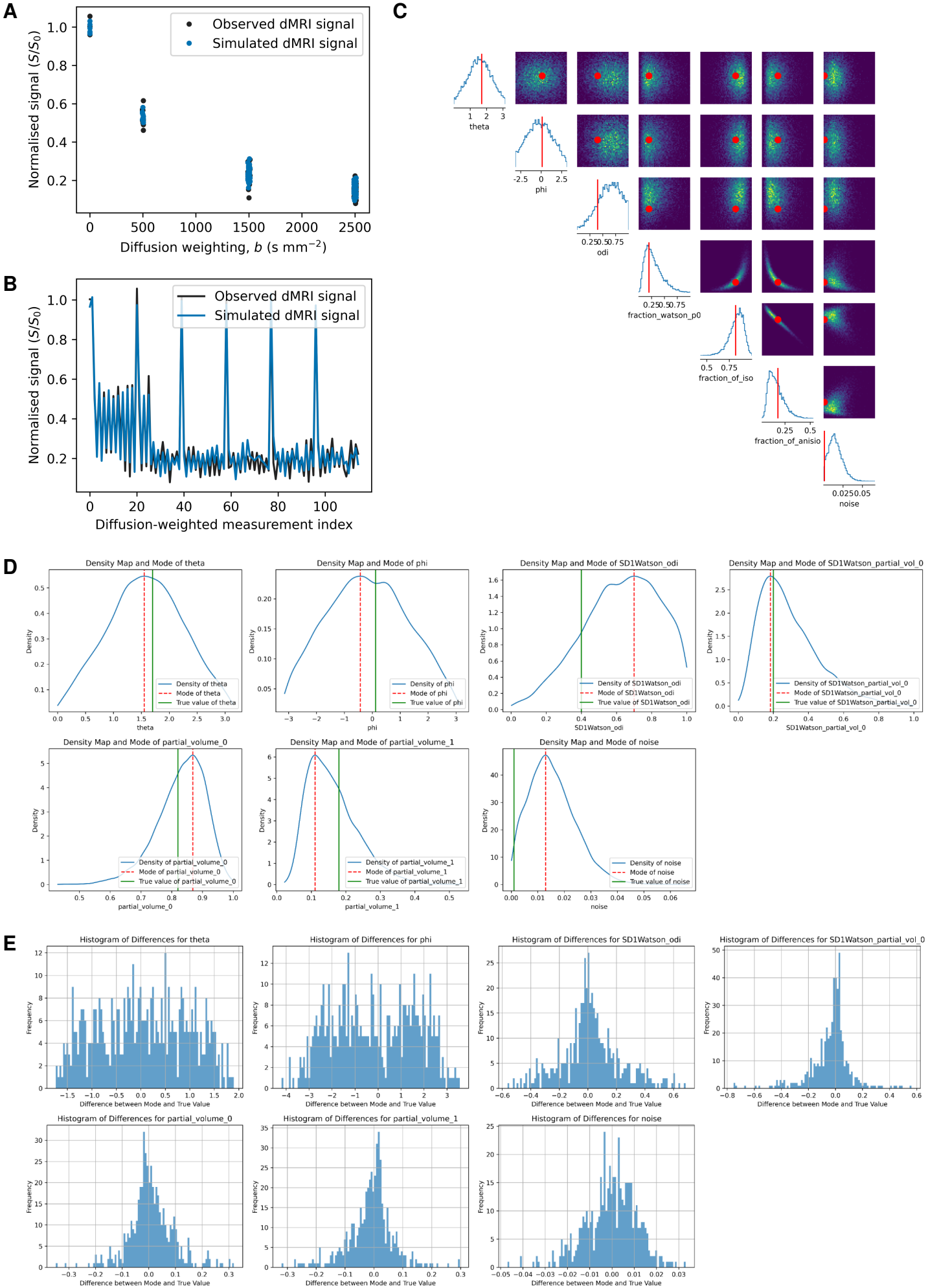
Posterior uncertainty in brain microstructure inference. (**A**) Normalized diffusion MRI signals and forward-model reconstructions from posterior-mean parameters, grouped by diffusion-weighting shell. (**B**) The same signals and reconstructions displayed in acquisition order. (**C**) Joint and marginal posterior distributions of seven model parameters for a synthetic observation, with ground truth indicated in red. (**D**) Marginal posterior densities (blue), posterior modes (red dashed), and ground truth (green) for the same synthetic observation. (**E**) Distributions of signed posterior-mode recovery errors across 500 independent simulated tests.

**Figure S2:**
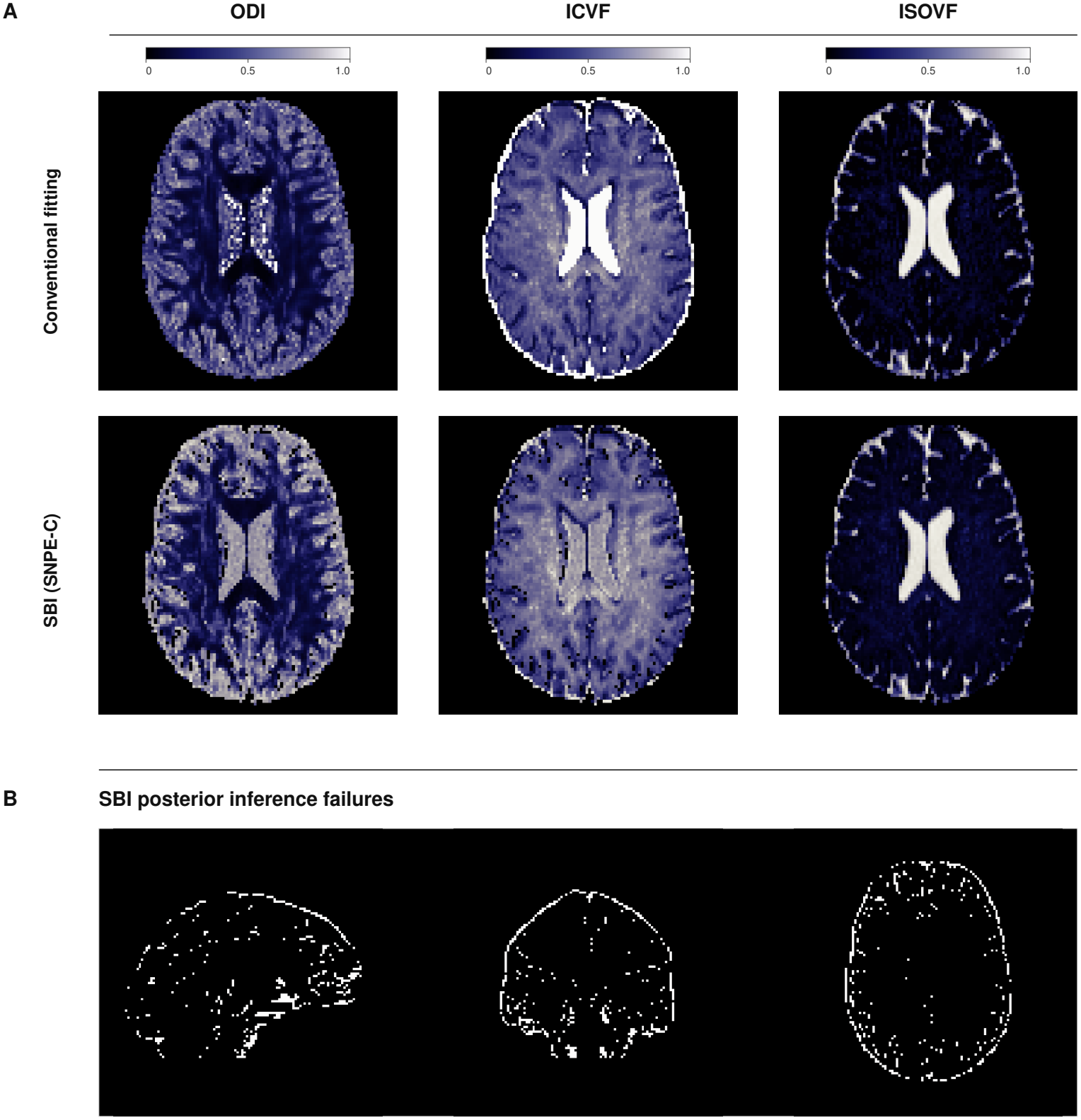
Whole-brain microstructural parameter estimates and inference quality control. (**A**) Whole-brain maps of orientation dispersion index (ODI), intracellular volume fraction (ICVF), and isotropic volume fraction (ISOVF), estimated using conventional NODDI fitting (top) and SNPE-C posterior means (bottom). (**B**) Spatial distribution of SBI inference failures in sagittal, coronal, and axial views. Inference failures include invalid signals, sampling exceptions, and non-finite posterior outputs.

**Figure S3:**
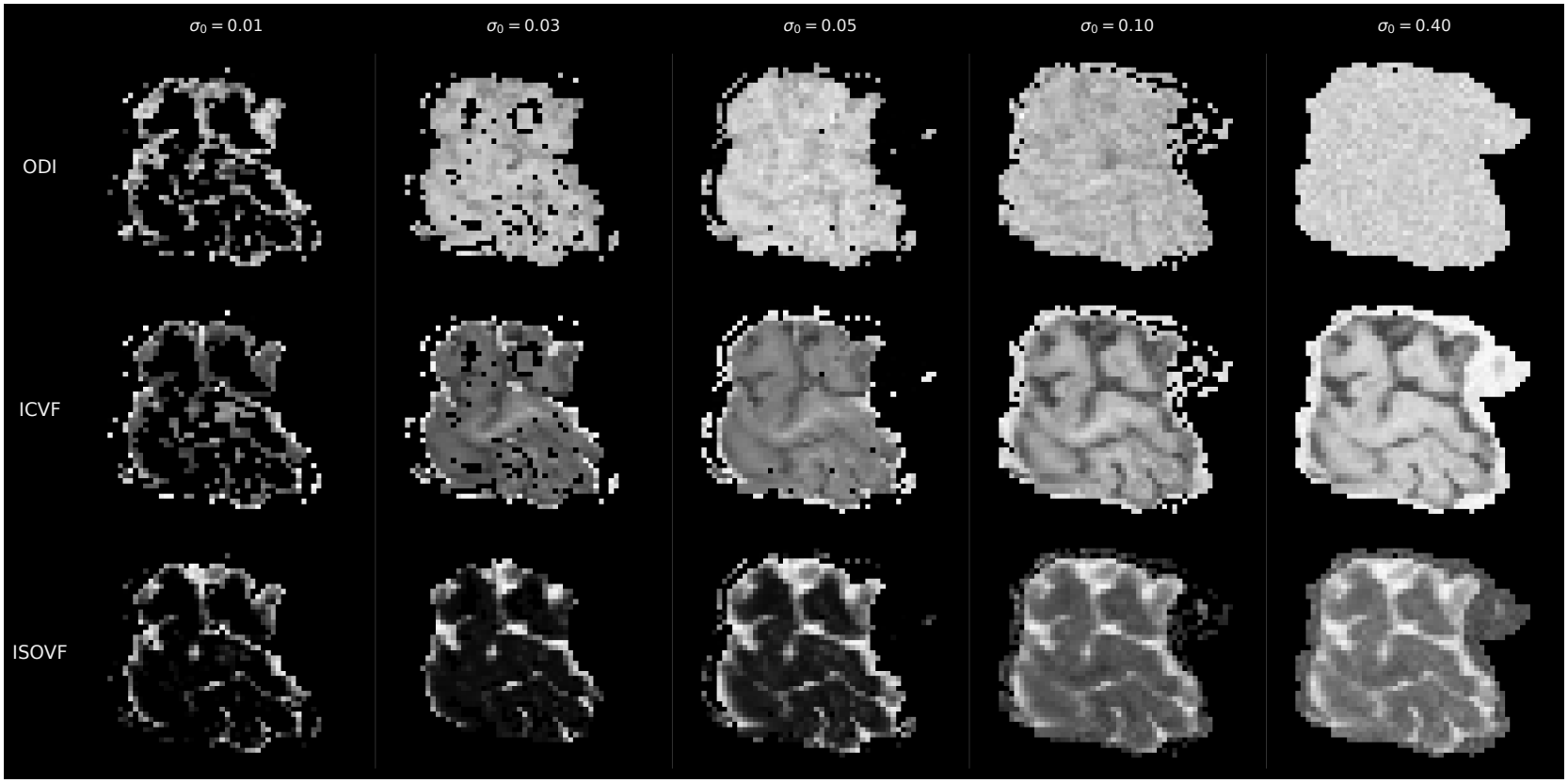
Sensitivity of brain microstructure parameters to noise. Posterior-mean maps of orientation dispersion index (ODI), intracellular volume fraction (ICVF), and isotropic volume fraction (ISOVF) are shown in rows under fixed Gaussian noise levels *σ*_0_ = 0.01, 0.03, 0.05, 0.10, and 0.40 (columns). Each condition was evaluated on the first 10,000 mask-indexed voxels with matched parameter-specific display ranges. The highest noise level represents an extreme-noise stress test outside the primary noise-prior range.

**Figure S4:**
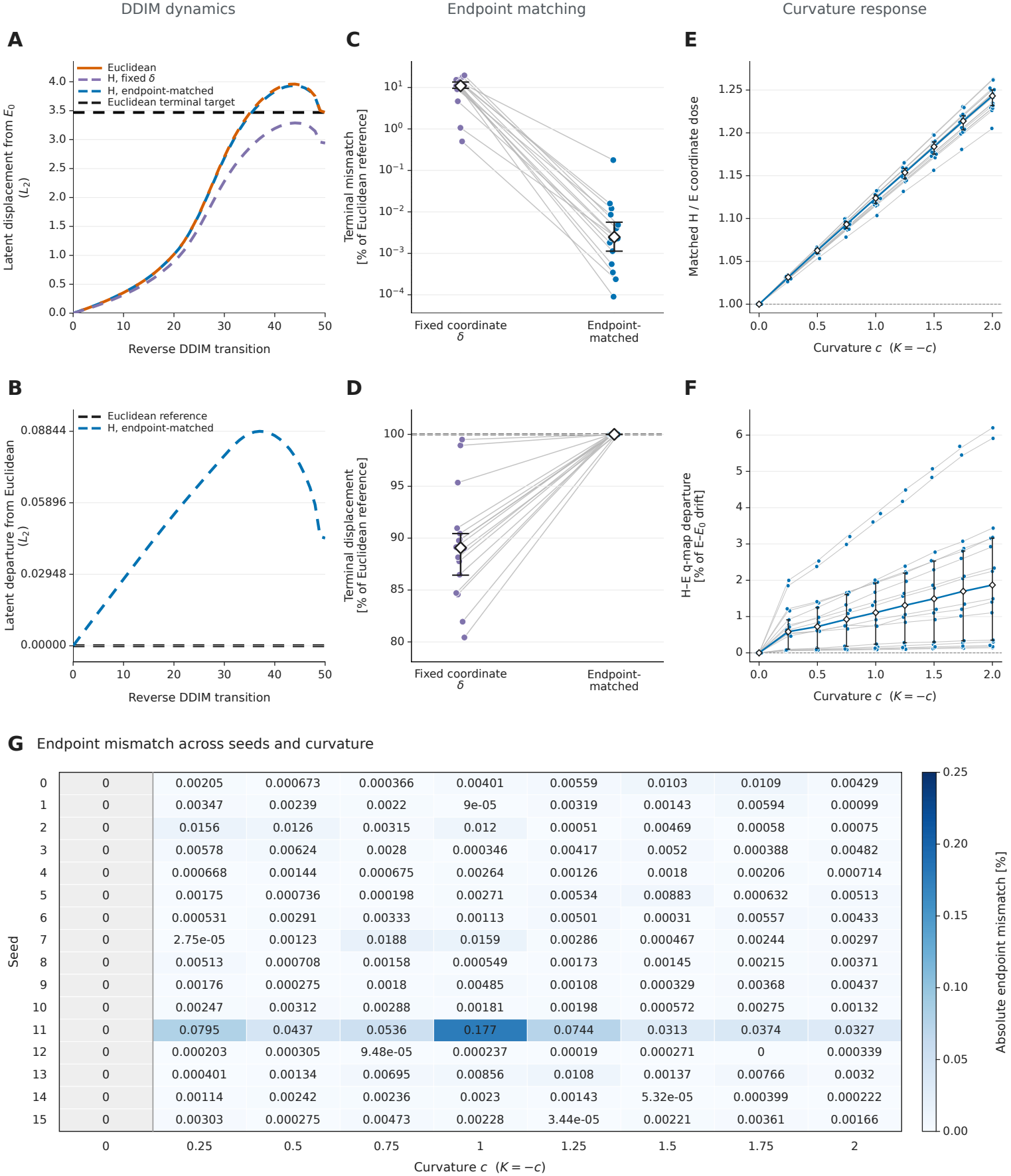
Stability and controllability of hyperbolic interventions in learned latent representations. (**A, B**) Latent displacement magnitude and Euclidean–hyperbolic trajectory divergence across 50 DDIM sampling steps. (**C, D**) Terminal displacement mismatch and relative displacement magnitude across 16 seeds, comparing fixed-dose and endpoint-matched hyperbolic interventions. (**E, F**) Curvature-dependent calibration of hyperbolic intervention dose and the resulting differences in decoded MRI tissue-property maps across 16 seeds. (**G**) Terminal displacement mismatch across 16 seeds and nine curvature conditions, with all 128 nonzero-curvature seed–condition combinations satisfying the prespecified 0.25% endpoint-matching tolerance.

**Figure S5:**
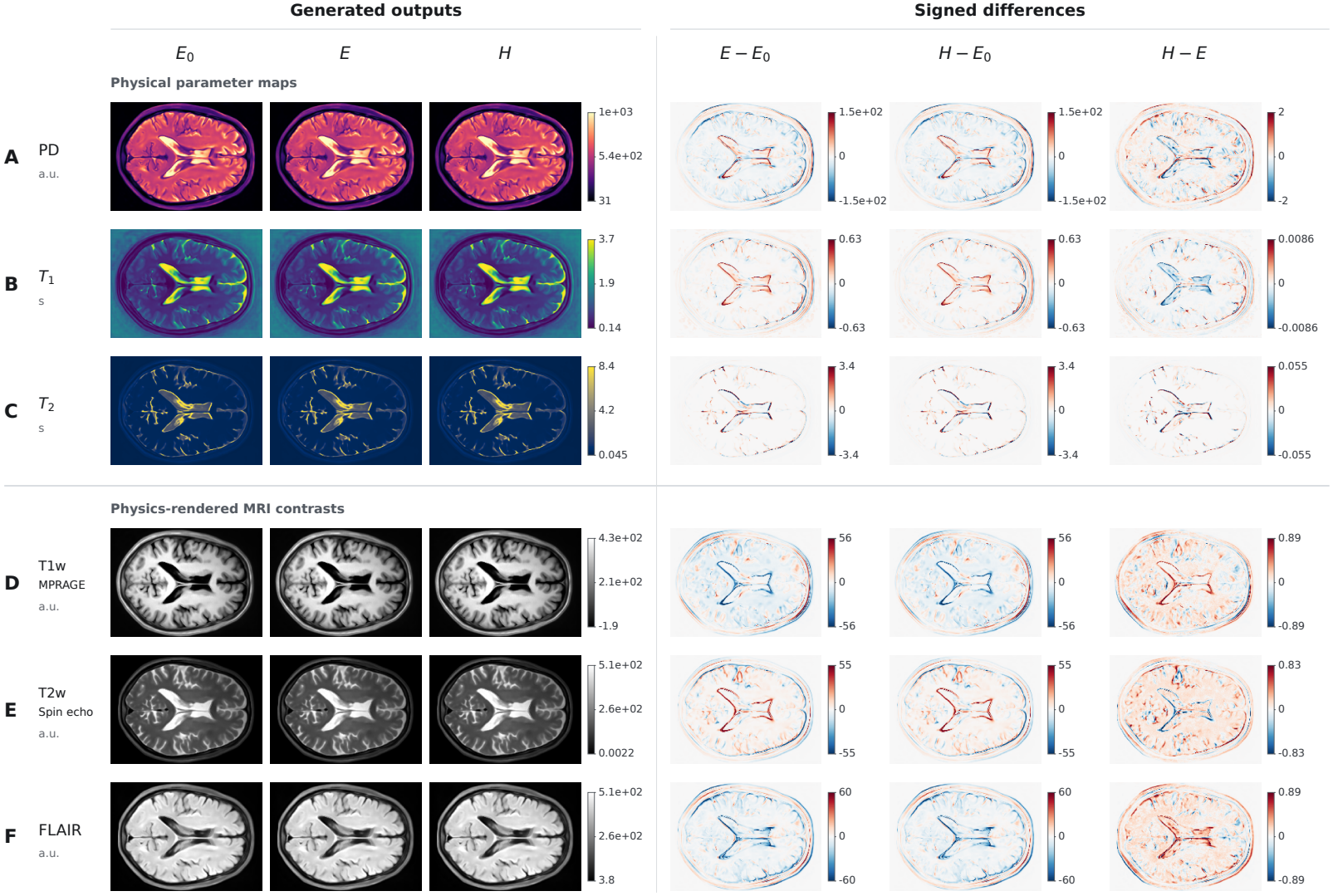
Spatial effects of endpoint-matched hyperbolic interventions across six MRI representations. (**A**–**F**) Proton density (PD), *T*_1_, *T*_2_, *T*_1_-weighted MPRAGE, *T*_2_-weighted spin-echo, and FLAIR, respectively. Each panel compares baseline (*E*_0_), Euclidean (*E*), and endpoint-matched hyperbolic (*H*) interventions and their signed differences (*E* − *E*_0_, *H* − *E*_0_, and *H* − *E*). Results are shown for seed 7 at curvature *K* = −1 (*c* = 1).

**Table S1:**
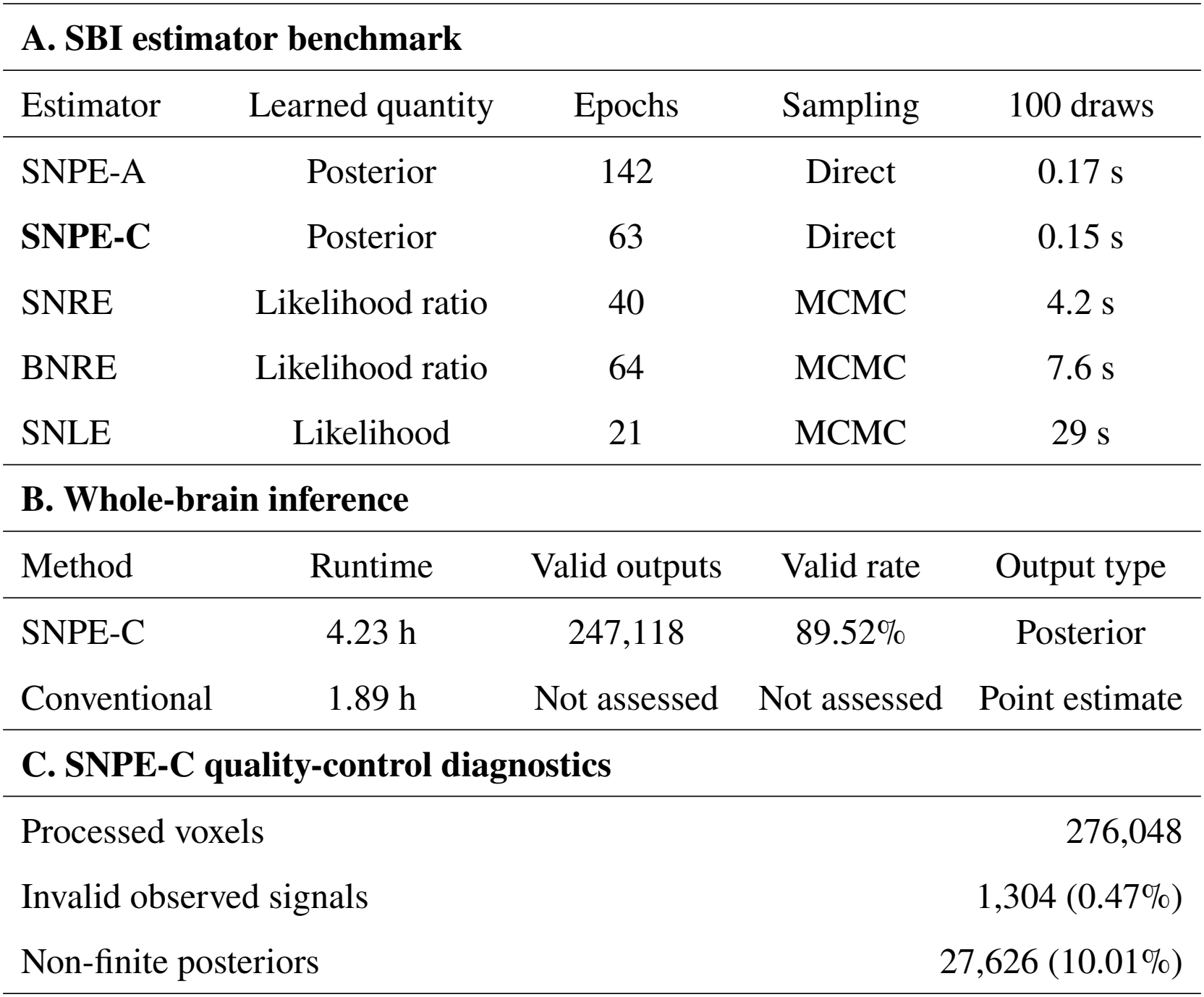
SBI estimator comparison and whole-brain microstructure inference. (A) Five SBI estimators trained on the same 29,971 valid simulated parameter–signal pairs. Sampling times refer to 100 posterior draws conditioned on one representative diffusion MRI signal. (B) Whole-brain inference records of SNPE-C and conventional NODDI fitting. (C) SNPE-C inference quality-control diagnostics.

| **A. SBI estimator benchmark** |  |  |  |  |
| Estimator | Learned quantity | Epochs | Sampling | 100 draws |
|---|---|---|---|---|
| SNPE-A | Posterior | 142 | Direct | 0.17 s |
| **SNPE-C** | Posterior | 63 | Direct | 0.15 s |
| SNRE | Likelihood ratio | 40 | MCMC | 4.2 s |
| BNRE | Likelihood ratio | 64 | MCMC | 7.6 s |
| SNLE | Likelihood | 21 | MCMC | 29 s |
| **B. Whole-brain inference** |  |  |  |  |
| Method | Runtime | Valid outputs | Valid rate | Output type |
| SNPE-C | 4.23 h | 247,118 | 89.52% | Posterior |
| Conventional | 1.89 h | Not assessed | Not assessed | Point estimate |
| **C. SNPE-C quality-control diagnostics** |  |  |  |  |
| Processed voxels |  |  | 276,048 |  |
| Invalid observed signals |  |  | 1,304 (0.47%) |  |
| Non-finite posteriors |  |  | 27,626 (10.01%) |  |

**Table S2:**
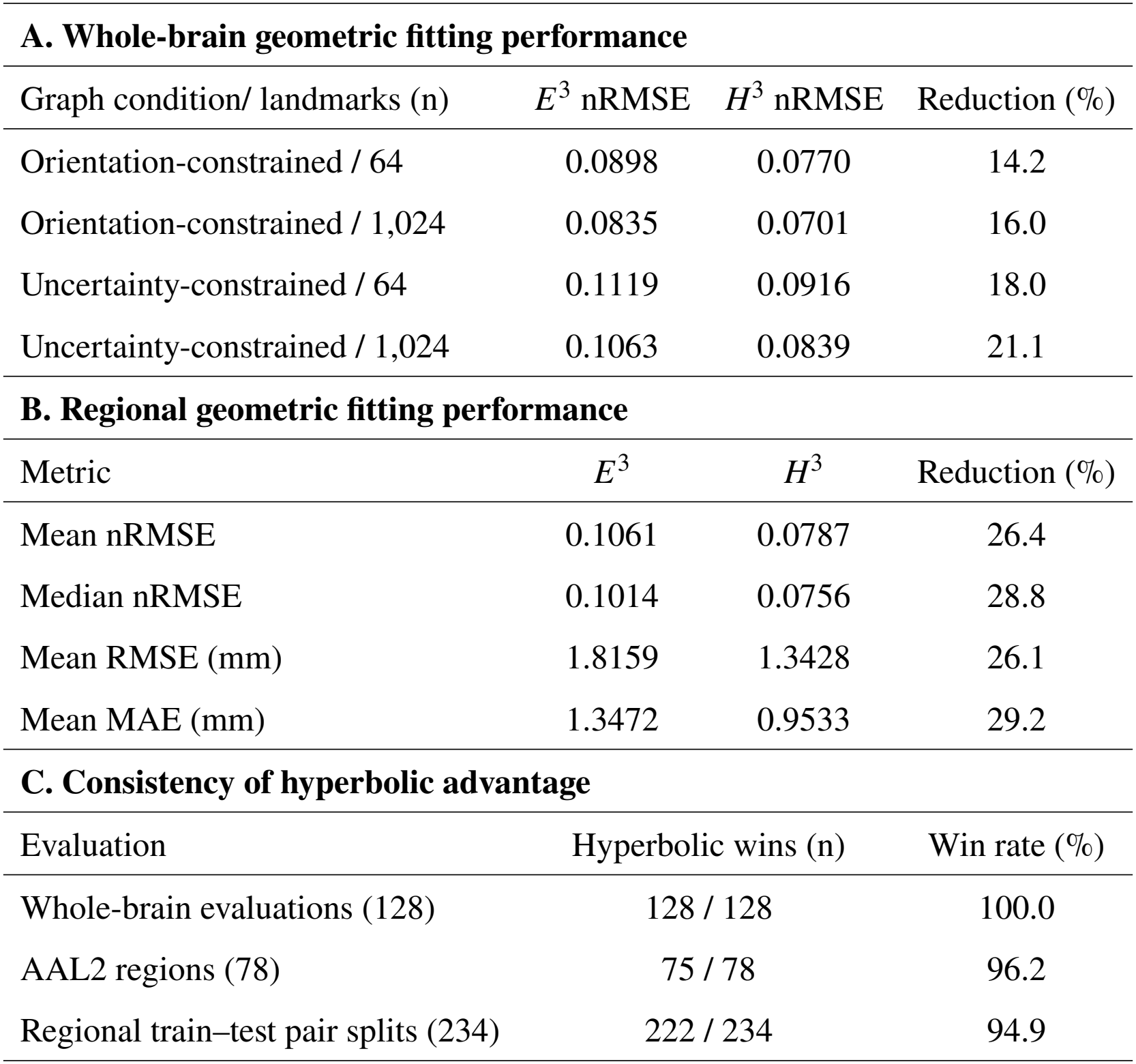
Hyperbolic embeddings better fit the brain structural connectome. (A) Whole-brain Euclidean (*E*^3^) and hyperbolic (*H*^3^) embedding performance at selected landmark sizes, averaged across eight spatial sampling seeds. (B) Held-out reconstruction accuracy across 78 eligible AAL2 regions. (C) Consistency of the hyperbolic advantage across whole-brain and regional evaluations.

| **A. Whole-brain geometric fitting performance** |  |  |  |
| Graph condition/ landmarks (n) | *E*<sup>3</sup> nRMSE | *H*<sup>3</sup> nRMSE | Reduction (%) |
|---|---|---|---|
| Orientation-constrained / 64 | 0.0898 | 0.0770 | 14.2 |
| Orientation-constrained / 1,024 | 0.0835 | 0.0701 | 16.0 |
| Uncertainty-constrained / 64 | 0.1119 | 0.0916 | 18.0 |
| Uncertainty-constrained / 1,024 | 0.1063 | 0.0839 | 21.1 |
| **B. Regional geometric fitting performance** |  |  |  |
| Metric | *E*<sup>3</sup> | *H*<sup>3</sup> | Reduction (%) |
| Mean nRMSE | 0.1061 | 0.0787 | 26.4 |
| Median nRMSE | 0.1014 | 0.0756 | 28.8 |
| Mean RMSE (mm) | 1.8159 | 1.3428 | 26.1 |
| Mean MAE (mm) | 1.3472 | 0.9533 | 29.2 |
| **C. Consistency of hyperbolic advantage** |  |  |  |
| Evaluation | Hyperbolic wins (n) |  | Win rate (%) |
| Whole-brain evaluations (128) | 128 / 128 |  | 100.0 |
| AAL2 regions (78) | 75 / 78 |  | 96.2 |
| Regional train–test pair splits (234) | 222 / 234 |  | 94.9 |

**Data S1: Multiseed curvature-response analysis of endpoint-matched hyperbolic interventions**. Source data from Experiment II comprising 864 evaluations across 16 random seeds, nine curvature settings (*c* = 0 to *c* = 2), and six MRI outputs: proton density (PD), *T*_1_, *T*_2_, *T*_1_-weighted MPRAGE, *T*_2_-weighted spin-echo, and FLAIR. For each evaluation, the dataset records the prescribed curvature, applied hyperbolic intervention dose, mean absolute differences among baseline (*E*_0_), Euclidean (*E*), and endpoint-matched hyperbolic (*H*) outputs, the normalized hyperbolic–Euclidean output difference (100 × MAE(*H, E*)/MAE(*E, E*_0_)), and the Pearson spatial correlation between the corresponding change maps (*H* − *E*_0_ and *E* − *E*_0_).

**Data S2: Whole-brain multiscale Euclidean and hyperbolic graph-embedding comparisons**.

Source data from Experiment III comprising 128 paired Euclidean–hyperbolic evaluations across two whole-brain structural graph conditions orientation-constrained and uncertainty-constrained (256 records), eight landmark sizes within the range [64 − 1, 024], and eight spatial sampling seeds per condition. The dataset reports training and held-out reconstruction errors for three-dimensional Euclidean (*E*^3^) and hyperbolic (*H*^3^) embeddings, using a fixed normalized hyperbolic curvature of *k* = −4. Reported metrics include normalized root-mean-square error (nRMSE), training and test pair counts, distance normalization factors, and optimizer convergence information.

**Data S3: Regional Euclidean and hyperbolic structural-connectome embedding comparisons**.

Source data from Experiment III comprising 234 paired evaluations across 78 eligible regions from the 120 AAL2 anatomical regions, with three randomized train–test partitions performed for each region. The dataset reports held-out graph-distance reconstruction errors for Euclidean and hyperbolic embeddings, including normalized root-mean-square error (nRMSE), root-mean-square error (RMSE, mm), mean absolute error (MAE, mm), and relative error reduction.

## Notes

https://github.com/ding9858/Hyperbolic_NeuroAI

### Competing Interest Statement

The authors have declared no competing interest.

## References and Notes

1. D. Hassabis, D. Kumaran, C. Summerfield, M. Botvinick, Neuroscience-inspired artificial intelligence. Neuron 95 (2), 245–258 (2017).

2. C. Summerfield, K. Stachenfeld, The recipe for intelligence in natural and artificial systems. Neuron 114 (19), 3569–3587 (2026).

3. W. S. McCulloch, W. Pitts, A logical calculus of the ideas immanent in nervous activity. The bulletin of mathematical biophysics 5 (4), 115–133 (1943).

4. F. Rosenblatt, The perceptron: a probabilistic model for information storage and organization in the brain. Psychological review 65 (6), 386 (1958).

5. J. J. Hopfield, Neural networks and physical systems with emergent collective computational abilities. Proceedings of the national academy of sciences 79 (8), 2554–2558 (1982).

6. Y. Hua, et al., Cannistraci-hebb training on ultra-sparse spiking neural networks, in International Conference on Learning Representations, vol. 2026 (2026), pp. 114755–114779.

7. Y. Song, et al., Inferring neural activity before plasticity as a foundation for learning beyond backpropagation. Nature neuroscience 27 (2), 348–358 (2024).

8. A. Zador, et al., Catalyzing next-generation artificial intelligence through neuroai. Nature communications 14 (1), 1597 (2023).

9. B. A. Richards, et al., A deep learning framework for neuroscience. Nature neuroscience 22 (11), 1761–1770 (2019).

10. The MICrONS Consortium, Functional connectomics spanning multiple areas of mouse visual cortex. Nature 640 (8058), 435–447 (2025).

11. S. Dorkenwald, et al., Neuronal wiring diagram of an adult brain. Nature 634 (8032), 124–138 (2024).

12. D. Krioukov, F. Papadopoulos, M. Kitsak, A. Vahdat, M. Boguná, Hyperbolic geometry of complex networks. Physical Review E—Statistical, Nonlinear, and Soft Matter Physics 82 (3), 036106 (2010).

13. A. Muscoloni, J. M. Thomas, S. Ciucci, G. Bianconi, C. V. Cannistraci, Machine learning meets complex networks via coalescent embedding in the hyperbolic space. Nature communications 8 (1), 1615 (2017).

14. T. O. Sharpee, An argument for hyperbolic geometry in neural circuits. Current opinion in neurobiology 58, 101–104 (2019).

15. M. Yao, A. Praturu, T. O. Sharpee, Multiscale hyperbolic embedding reveals hierarchical structure in complex biological systems. npj Systems Biology and Applications (2026).

16. A. Allard, M. Á . Serrano, Navigable maps of structural brain networks across species. PLoS computational biology 16 (2), e1007584 (2020).

17. M. Nickel, D. Kiela, Poincaré embeddings for learning hierarchical representations. Advances in neural information processing systems 30 (2017).

18. O. Ganea, G. Bécigneul, T. Hofmann, Hyperbolic neural networks. Advances in neural information processing systems 31 (2018).

19. C.-W. Huang, M. Aghajohari, J. Bose, P. Panangaden, A. Courville, Riemannian diffusion models. Advances in Neural Information Processing Systems 35, 2750–2761 (2022).

20. H. Zhang, P. D. Rich, A. K. Lee, T. O. Sharpee, Hippocampal spatial representations exhibit a hyperbolic geometry that expands with experience. Nature Neuroscience 26 (1), 131–139 (2023).

21. Y. Zhou, B. H. Smith, T. O. Sharpee, Hyperbolic geometry of the olfactory space. Science advances 4 (8), eaaq1458 (2018).

22. M. Zheng, A. Allard, P. Hagmann, Y. Alemán-Gómez, M. Á . Serrano, Geometric renormalization unravels self-similarity of the multiscale human connectome. Proceedings of the National Academy of Sciences 117 (33), 20244–20253 (2020).

23. W. Whi, S. Ha, H. Kang, D. S. Lee, Hyperbolic disc embedding of functional human brain connectomes using resting-state fMRI. Network Neuroscience 6 (3), 745–764 (2022).

24. E. Mathieu, C. Le Lan, C. J. Maddison, R. Tomioka, Y. W. Teh, Continuous hierarchical representations with poincaré variational auto-encoders. Advances in neural information processing systems 32 (2019).

25. A. Lou, M. Xu, A. Farris, S. Ermon, Scaling riemannian diffusion models. Advances in Neural Information Processing Systems 36, 80291–80305 (2023).

26. Y.-H. Park, M. Kwon, J. Choi, J. Jo, Y. Uh, Understanding the latent space of diffusion models through the lens of riemannian geometry. Advances in Neural Information Processing Systems 36, 24129–24142 (2023).

27. X. Fu, et al., Hyperbolic Geometric Latent Diffusion Model for Graph Generation, in Proceedings of the 41st International Conference on Machine Learning (PMLR), vol. 235 of Proceedings of Machine Learning Research (2024), pp. 14102–14124, https://proceedings.mlr.press/v235/fu24c.html.

28. D. Wu, Y.-C. Hung, B. Yuille, J. E. Fitzgerald, H. Liu, Hyperbolic Neural Population Geometry Benefits Computation, in Proceedings of the 43rd International Conference on Machine Learning (PMLR), vol. 306 of Proceedings of Machine Learning Research (2026), pp. 136027–136063, https://proceedings.mlr.press/v306/wu26x.html.

29. C. V. Cannistraci, A. Muscoloni, Geometrical congruence, greedy navigability and myopic transfer in complex networks and brain connectomes. Nature Communications 13 (1), 7308 (2022).

30. P. J. Basser, J. Mattiello, D. LeBihan, MR diffusion tensor spectroscopy and imaging. Biophysical journal 66 (1), 259–267 (1994).

31. H. Zhang, T. Schneider, C. A. Wheeler-Kingshott, D. C. Alexander, NODDI: practical in vivo neurite orientation dispersion and density imaging of the human brain. Neuroimage 61 (4), 1000–1016 (2012).

32. T. E. Behrens, et al., Characterization and propagation of uncertainty in diffusion-weighted MR imaging. Magnetic Resonance in Medicine: An Official Journal of the International Society for Magnetic Resonance in Medicine 50 (5), 1077–1088 (2003).

33. T. E. Behrens, H. J. Berg, S. Jbabdi, M. F. Rushworth, M. W. Woolrich, Probabilistic diffusion tractography with multiple fibre orientations: What can we gain? neuroimage 34 (1), 144–155 (2007).

34. P.-D. Tudosiu, et al., Realistic morphology-preserving generative modelling of the brain. Nature Machine Intelligence 6 (7), 811–819 (2024).

35. Y. Wang, et al., Toward general text-guided multimodal brain MRI synthesis for diagnosis and medical image analysis. Cell Reports Medicine 6 (6) (2025).

36. A. Tejero-Cantero, et al., sbi: A toolkit for simulation-based inference. Journal of Open Source Software 5 (52), 2505 (2020), doi:10.21105/joss.02505, https://doi.org/10.21105/joss.02505.

37. J. P. Manzano-Patrón, et al., Uncertainty mapping and probabilistic tractography using Simulation-based Inference in diffusion MRI: A comparison with classical Bayes. Medical Image Analysis 103, 103580 (2025).

38. I. O. Jelescu, J. Veraart, E. Fieremans, D. S. Novikov, Degeneracy in model parameter estimation for multi-compartmental diffusion in neuronal tissue. NMR in Biomedicine 29 (1), 33–47 (2016).

39. S. Lüpke, Y. Yeganeh, E. Adeli, N. Navab, A. Farshad, Physics-informed latent diffusion for multimodal brain mri synthesis, in International Conference on Medical Image Computing and Computer-Assisted Intervention (Springer) (2024), pp. 198–207.

40. M. Jenkinson, C. F. Beckmann, T. E. Behrens, M. W. Woolrich, S. M. Smith, Fsl. Neuroimage 62 (2), 782–790 (2012).

41. R. H. Fick, D. Wassermann, R. Deriche, The Dmipy toolbox: diffusion MRI multi-compartment modeling and microstructure recovery made easy. Frontiers in neuroinformatics 13, 64 (2019).

42. D. Greenberg, M. Nonnenmacher, J. Macke, Automatic posterior transformation for likelihood-free inference, in International conference on machine learning (PMLR) (2019), pp. 2404–2414.

43. J. Song, C. Meng, S. Ermon, Denoising Diffusion Implicit Models, in International Conference on Learning Representations (2021), https://openreview.net/forum?id=St1giarCHLP.

44. R. Rombach, A. Blattmann, D. Lorenz, P. Esser, B. Ommer, High-resolution image synthesis with latent diffusion models, in 2022 IEEE/CVF conference on computer vision and pattern recognition (CVPR) (ieee) (2022), pp. 10684–10695.

45. O. Sporns, G. Tononi, R. Kötter, The human connectome: a structural description of the human brain. PLoS computational biology 1 (4), e42 (2005).

46. P. Hagmann, et al., Mapping human whole-brain structural networks with diffusion MRI. PloS one 2 (7), e597 (2007).

47. P. Hagmann, et al., Mapping the structural core of human cerebral cortex. PLoS biology 6 (7), e159 (2008).

48. D. C. Van Essen, et al., The WU-Minn human connectome project: an overview. Neuroimage 80, 62–79 (2013).

49. S. Jbabdi, H. Johansen-Berg, Tractography: where do we go from here? Brain connectivity 1 (3), 169–183 (2011).

50. I. Yakushev, et al., Mapping covariance in brain FDG uptake to structural connectivity. European journal of nuclear medicine and molecular imaging 49 (4), 1288–1297 (2022).

51. F. Sala, C. De Sa, A. Gu, C. Ré, Representation tradeoffs for hyperbolic embeddings, in International conference on machine learning (PMLR) (2018), pp. 4460–4469.

52. M. Nickel, D. Kiela, Learning continuous hierarchies in the lorentz model of hyperbolic geometry, in International conference on machine learning (PMLR) (2018), pp. 3779–3788.

53. E. T. Rolls, M. Joliot, N. Tzourio-Mazoyer, Implementation of a new parcellation of the orbitofrontal cortex in the automated anatomical labeling atlas. Neuroimage 122, 1–5 (2015).

54. B. B. Avants, et al., A reproducible evaluation of ANTs similarity metric performance in brain image registration. Neuroimage 54 (3), 2033–2044 (2011).

55. J. G. White, E. Southgate, J. N. Thomson, S. Brenner, The structure of the nervous system of the nematode Caenorhabditis elegans: the mind of a worm. Phil. Trans. R. Soc. Lond 314 (1), 340 (1986).

56. S. J. Cook, et al., Whole-animal connectomes of both Caenorhabditis elegans sexes. Nature 571 (7763), 63–71 (2019).

57. S. Kato, et al., Global brain dynamics embed the motor command sequence of Caenorhabditis elegans. Cell 163 (3), 656–669 (2015).

58. F. Randi, A. K. Sharma, S. Dvali, A. M. Leifer, Neural signal propagation atlas of Caenorhabditis elegans. Nature 623 (7986), 406–414 (2023).

59. M. T. D. Z. Berberoglu, S. Guo, The dorsal pallium in zebrafish, Danio rerio (Cyprinidae, Teleostei). Brain Res 1381 (95), 105 (2011).

60. M. Kunst, et al., A cellular-resolution atlas of the larval zebrafish brain. Neuron 103 (1), 21–38 (2019).

61. F. Svara, et al., Automated synapse-level reconstruction of neural circuits in the larval zebrafish brain. Nature Methods 19 (11), 1357–1366 (2022), doi:10.1038/s41592-022-01621-0.

62. M. B. Ahrens, M. B. Orger, D. N. Robson, J. M. Li, P. J. Keller, Whole-brain functional imaging at cellular resolution using light-sheet microscopy. Nature methods 10 (5), 413–420 (2013).

63. E. A. Naumann, et al., From whole-brain data to functional circuit models: the zebrafish optomotor response. Cell 167 (4), 947–960 (2016).

64. I. Yakushev, A. Drzezga, C. Habeck, Metabolic connectivity: methods and applications. Current opinion in neurology 30 (6), 677–685 (2017).

65. W. Whi, et al., Characteristic functional cores revealed by hyperbolic disc embedding and k-core percolation on resting-state fMRI. Scientific reports 12 (1), 4887 (2022).

66. B. M. Lake, R. Salakhutdinov, J. B. Tenenbaum, Human-level concept learning through probabilistic program induction. Science 350 (6266), 1332–1338 (2015).

67. L. Markson, P. Bloom, Evidence against a dedicated system for word learning in children. Nature 385 (6619), 813–815 (1997).

68. R. Harpaz, et al., Experience-dependent modulation of collective behavior in larval zebrafish. Nature Communications (2026).

69. R. Harpaz, et al., Collective behavior emerges from genetically controlled simple behavioral motifs in zebrafish. Science advances 7 (41), eabi7460 (2021).

70. H. Markram, J. Lübke, M. Frotscher, B. Sakmann, Regulation of synaptic efficacy by coincidence of postsynaptic APs and EPSPs. Science 275 (5297), 213–215 (1997).

71. G.-q. Bi, M.-m. Poo, Synaptic modifications in cultured hippocampal neurons: dependence on spike timing, synaptic strength, and postsynaptic cell type. The Journal of neuroscience 18 (24), 10464–10472 (1998).

72. N. Caporale, Y. Dan, Spike timing–dependent plasticity: a Hebbian learning rule. Annu. Rev. Neurosci. 31 (1), 25–46 (2008).

73. M. S. Halvagal, F. Zenke, The combination of Hebbian and predictive plasticity learns invariant object representations in deep sensory networks. Nature neuroscience 26 (11), 1906–1915 (2023).

74. S. Jbabdi, S. N. Sotiropoulos, A. M. Savio, M. Graña, T. E. J. Behrens, Model-based analysis of multishell diffusion MR data for tractography: How to get over fitting problems. Magnetic Resonance in Medicine 68 (6), 1846–1855 (2012), doi:10.1002/mrm.24204.

75. P. J. LaMontagne, T. L. S. Benzinger, J. C. Morris, et al., OASIS-3: Longitudinal Neuroimaging, Clinical, and Cognitive Dataset for Normal Aging and Alzheimer Disease. medRxiv (2019), doi:10.1101/2019.12.13.19014902, https://doi.org.

76. G. Papamakarios, I. Murray, Fast ε-free inference of simulation models with bayesian conditional density estimation. Advances in neural information processing systems 29 (2016).

77. G. Papamakarios, D. Sterratt, I. Murray, Sequential neural likelihood: Fast likelihood-free inference with autoregressive flows, in The 22nd international conference on artificial intelligence and statistics (PMLR) (2019), pp. 837–848.

78. J. Hermans, V. Begy, G. Louppe, Likelihood-free MCMC with amortized approximate ratio estimators, in International conference on machine learning (PMLR) (2020), pp. 4239–4248.

79. A. Delaunoy, J. Hermans, F. Rozet, A. Wehenkel, G. Louppe, Towards reliable simulation-based inference with balanced neural ratio estimation. Advances in Neural Information Processing Systems 35, 20025–20037 (2022).

